# Thylakoidal Tat translocase - a role model for Tat-dependent protein transport

**DOI:** 10.64898/2026.12.10.772824

**Authors:** Nicolas Kistner, Matthias Reimers, Bationa Bennewitz, Ralf Bernd Klösgen

**Affiliations:** Institute of Biology – Plant Physiology, Martin Luther University Halle-Wittenberg, Weinbergweg 10, 06120 Halle/Saale, Germany; Institute of Medical Immunology, Martin Luther University Halle-Wittenberg, Magdeburger Straße 2, 06112 Halle/Saale, Germany

**Keywords:** Alphafold prediction, bacteria, chloroplast, mitochondria, Tat complex, transport mechanism, Twin-arginine translocation

## Abstract

The Twin-arginine translocation (Tat) pathway is capable of transporting folded passenger proteins across ion-tight membranes by utilizing the transmembrane proton motive force. During transport, the Tat substrates, which comprise a signal peptide with an indicative twin pair of arginine residues, remain bound to the membrane-integral Tat receptor complex. In chloroplasts, this receptor consists of a homo-trimeric TatC core complex (TatC_3_) to which three TatB subunits are bound independently of one another (TatB_3_C_3_). AlphaFold prediction of these complexes and of their orthologs from bacteria and plant mitochondria demonstrate a largely conserved structure, despite the fact that in some cases TatA instead of TatB is found (TatA_3_C_3_). In all instances, a *cis-*side, bowl-shaped cavity of ∼ 140 nm³ and a *trans-*side lens-shutter seal is found. Molecular-dynamics simulations confirmed that water molecules can enter the cavity but cannot pass across the *trans*-side seal. We propose a working model in which the passenger proteins remain accommodated in the bowl during transport, while the actual translocase function depends on conformational changes within the TatB_3_C_3_ complex that are triggered by TatA.

## Introduction

The Twin-arginine translocation (Tat) pathway, which is operating in the thylakoid membranes of chloroplasts and cyanobacteria, in the inner mitochondrial membranes of plants and basal eukaryotes, and in the cytoplasmic membranes of bacteria and archaea (Mould and Robinson, 1991; Sargent et al., 1998; Rose et al., 2002; Jongbloed et al., 2004; Aldridge et al., 2008; Carrie et al., 2016), facilitates the membrane passage of folded proteins from a plasmatic compartment (chloroplast stroma, mitochondrial matrix, bacterial cytoplasm) into a non-plasmatic compartment (thylakoid lumen, mitochondrial inter membrane space, bacterial periplasm or surface). It is energized by the membrane potential generated during photosynthetic or respiratory electron transport (Alder and Theg, 2003) and translocates substrate proteins that possess signal peptides containing a twin-pair of arginine residues upstream of the hydrophobic core domain (Chaddock et al., 1995). This unique transport pathway probably evolved to facilitate the membrane transfer of proteins carrying complex cofactors such as Fe/S clusters, although in chloroplasts substrate proteins lacking such cofactors are likewise found.

In most systems, Tat translocase is composed of three subunits, namely TatA, TatB, and TatC (in chloroplasts also called Tha4, Hcf106, and cpTatC, respectively), although Tat machineries consisting of only TatC and either TatA or TatB have also been described (Jongbloed et al., 2004; Schäfer et al., 2020). TatC is the largest Tat component comprising six transmembrane helices forming a compact fold within the membrane, and N- and C-terminal hydrophilic segments exposed to the plasmatic phase (Rollauer et al., 2012; Ramasamy et al., 2013). In contrast, TatA and TatB have each a single N-terminal transmembrane helix followed by a soluble, hydrophilic part in the plasmatic phase which comprises a short hinge region, one (TatA) or two (TatB) amphipathic helices, and an apparently unstructured hydrophilic C-terminal domain of variable size (Hu et al., 2010; Rodriguez et al., 2013; Zhang et al., 2014; Pettersson et al., 2018).

Despite these similarities in structure, which are indicative of a close evolutionary relationship, TatA and TatB fulfil completely different functions in the transport process. TatB is exclusively found in the membrane where it is assembled together with TatC into hetero-oligomeric TatBC receptor complexes with an apparent molecular mass of ∼ 600 kDa (Berghöfer and Klösgen, 1999; Bolhuis et al., 2001; Cline and Mori, 2001; Fincher et al., 2003). In contrast, TatA is recruited only temporarily to this complex to facilitate the actual membrane translocation of the Tat substrate (Dabney-Smith et al., 2003; Frielingsdorf et al., 2008; Hauer et al., 2013; Hauer et al., 2017). How this function is provided is still a matter of debate. In one of the current working models, multiple TatA molecules assemble on demand into a multimeric membrane pore that is adapted to the size of the substrate protein (Berks et al., 2000; Mori and Cline, 2002; Gohlke et al., 2005; Rodriguez et al., 2013). A second model suggests a membrane-destabilizing function of TatA caused by its seemingly short N-terminal transmembrane helix, which in turn leads to the transport of the substrate directly through the lipid bilayer (Brüser and Sanders, 2003; Natale et al., 2008; Hou et al., 2018; Asher and Theg, 2021; Tran et al., 2026). Finally, in a third model, a catalytic, co-enzymatic function of TatA was proposed, which activates the integral TatBC complex to operate as the actual membrane translocase (Hauer et al., 2013).

Yet, in all three working models, the hetero-oligomeric TatBC complex plays the crucial role as the receptor for the Tat substrates, and it was therefore a major step forward in the structural analysis that the TatBC complex could be solubilized in intact form from thylakoid membranes and partially purified by affinity chromatography (Reimers et al., 2025). Biochemical characterization of this complex has suggested a structural arrangement consisting of a stable homo-trimeric TatC core complex (TatC_3_) to which three TatB subunits are bound independently of one another, ultimately forming the fully functional TatB_3_C_3_ complex. This trimeric arrangement was recently confirmed by two independent cryo-electron microscopy (cryo-EM) analyses of the TatBC receptor complex from *E. coli* (Zhao and Sazanov, 2026; Deme et al., 2026). Yet, for the Tat complexes of chloroplasts or other plant organelles, no such structural data are available to date. In the work presented here, we have therefore employed the AlphaFold prediction algorithm as a complementary approach (i) to evaluate potential alternative oligomeric arrangements of such Tat complexes, (ii) to compare the thylakoidal TatBC complex with corresponding complexes from other bacterial and organellar systems, (iii) to study the binding of Tat substrates to the complex, and (iv) to assess the functional contribution of TatA during the transport process.

## Materials and methods

### Structure Prediction and Analysis

Structural models of the Tat receptor complexes were generated with AlphaFold 3 (AF3) *via* the AlphaFold Server (Abramson et al., 2024). In almost all instances, the amino acid sequences of the respective mature proteins, i.e., excluding the membrane targeting and transport signals, were analyzed. Only for the Tat substrate OEC16, the precursor protein comprising the Tat signal peptide was used. Each prediction was run with 5 models generated, and the model shown in the figures was selected according to the highest-ranking score. Since the AlphaFold Server does not allow users to change any algorithm setting, all predictions were performed with the default parameters.

Models were visualized and analyzed in UCSF ChimeraX version 1.10 (Pettersen et al., 2021; Meng et al., 2023). While all dimensions and distances within the structures were determined for the complete mature proteins using the built-in measurement tools in ChimeraX, disordered regions of the proteins were omitted from being displayed for the sake of clarity and better illustration. The decision was based on visual inspection of the per-residue pLDDT coloring, i.e., residues with pLDDT values ≥ 70 were regarded as confidently predicted, while residues with pLDDT values < 50 were disregarded for display. Residues with intermediate pLDDT values (50 – 70) were assessed individually according to their position within the complex and their contribution to the overall fold.

To compare our models as predicted by AF3 with the cryo-EM structure of the *E. coli* TatB₃C₃– SufI complex (PDB 9R91; Zhao and Sazanov, 2026), structures were superimposed using the ChimeraX Matchmaker tool (Meng et al., 2006), which performs a sequence-based alignment followed by superposition of the matched C_α_ atoms.

### Atomistic molecular dynamics simulations (MDS)

All atoms were parameterized with the CHARMM36m force field (Klauda et al., 2010; Best et al., 2012; Huang et al., 2017) including explicit TIP3P water (Jorgensen et al., 1983). Membrane bilayers composed of thylakoid lipids (see suppl. Table S1) in aqueous environments (88 mM NaCl, neutralizing) (van Eerden et al., 2015; Pogozheva et al., 2022) were assembled using the Membrane/Bilayer Builder of CHARMM-GUI (Jo et al., 2008; Wu et al., 2014; Lee et al., 2019) and equilibrated with the CHARMM-GUI six-step protocol (1.875 ns in total) using GROMACS 2024.4 (van der Spoel et al., 2005; Abraham et al., 2015). The predicted protein complexes were then inserted into the membrane using the membed feature of GROMACS 2019.6 (Yesylevskyy, 1986; Wolf et al., 2010). Briefly, the protein complex in question was shrunk to 10% in the XY-dimensions, placed into the membrane, and lipids within 0.22 nm were removed. To compensate for the asymmetric funnel-like shape of the protein complex, the ndiff parameter was set to remove 30 additional lipid molecules from the upper leaflet compared to the lower leaflet. Then, the protein complex was inflated to full size in a short simulation, and the system was neutralized by addition of Na+ or Cl– ions. The topology data were combined and adapted with the aid of the Python library gromologist (Wieczór et al., 2025). A step-by-step description of the procedure can be found in the Supplementary Material as well as at the GROMACS discussion forum (https://gromacs.bioexcel.eu/t/using-membed-option-in-gromacs/12279/4). The systems were then energy-minimized and equilibrated in a similar CHARMM-GUI-style scheme as above, during which positional restraints on the protein backbone, protein side chains, and lipid head groups, as well as lipid dihedral restraints, were gradually released. The final systems measured approximately 15 × 15 × 11.5 nm, contained ∼300,000 atoms, and were simulated in triplicate using GROMACS 2024.4 for 500 ns (TatC_3_) with LINCS-constrained hydrogen bonds and 2 fs time step under NPT conditions at 20°C, the physiologic ambient temperature of pea plants, and 1 bar using the C-rescale barostat and v-rescale thermostat with semi-isotropic coupling. The TatB_3_C_3_ simulations at 20°C were run for at least 410 ns each; the planned 500 ns could not be completed due to the decommissioning of the compute cluster. All three replicates of each experimental track used the same predicted protein complex, whereas the surrounding membranes were independently generated for each system. Initial velocities and other stochastic parameters were assigned independently for every replicate to obtain independent trajectories. Computations were performed on the IANVS high-performance computing cluster of the IT Service Center (ITZ), Martin Luther University Halle-Wittenberg.

### Analysis of MDS data

Calculation of root mean square deviation (RMSD), root mean square fluctuation (RMSF), and radius of gyration from protein backbone atom coordinates was carried out using the Python library MDAnalysis 2.10.0 (Theobald, 2005; Liu et al., 2010; Michaud-Agrawal et al., 2011; Gowers et al., 2016). Images of the setups and individual molecules were created using vmd 2.0.0 (Humphrey et al., 1996) and the RMSD 2.3 plugin for RMSD alignment. For analysis of the water density distribution, vmd and the VolMap Tool were used to calculate and visualize volumetric maps. Due to the membrane relaxing after the membed protein inflation procedure (suppl. Fig. S1), the first 100 ns of each simulation were marked in grey (RMSD, radius of gyration) or omitted from the analysis (RMSF).

### Estimation of the volume of the bowl-like stromal opening of the TatC_3_ and TatB_3_C_3_ complexes

The cavity volume of the trimeric TatC_3_ and TatB_3_C_3_ complexes was estimated using an idealized composite geometric model consisting of a spherical and a cylindrical component, both sharing a common radius of 2.6 nm. The spherical contribution was calculated using the analytical expression V_sph_ = (4/3) πr^3^, resulting in a volume of ∼ 75 nm^3^. The remaining accessible volume was attributed to a coaxial cylindrical extension described by V_cyl_ = πr^2^h. The cylinder height *h* was determined by subtracting the spherical volume from the total target volume and solving the resulting expression, yielding *h* ∼ 3 nm. The resulting geometry therefore corresponds to a spherical cavity smoothly extended by a short cylindrical channel, giving an overall volume of ∼ 140 nm^3^.

## Results

### Structure of the thylakoidal TatC core complex

Experimental data obtained with affinity-purified thylakoidal TatBC receptor complexes from pea (*Pisum sativum*) have shown that the core of the Tat complex is a stable, trimeric TatC_3_ assembly that is preserved even when treated with heat or detergent (Reimers et al., 2025). Structure prediction of such homomeric TatC_3_ complexes using the AlphaFold prediction program (AF3) reveals a bowl-like structure with a prominent opening to the stromal (*cis-*)side of the membrane (Fig. 1A,D). The individual TatC subunits within this complex are separated from each other by wedge-shaped gaps with an angle of ∼ 60° (Fig. 1C). The structure of each single TatC subunit (Fig. 1E) corresponds well to the crystal structure of TatC from the hyperthermophilic bacterium *Aquifex aeolicus* (Rollauer et al., 2012; Ramasamy et al., 2013). As a result, each TatC subunit shows a compact hydrophobic core of glove-like shape. In the trimeric TatC_3_ assembly as predicted by AF3, the pockets of the three gloves together form the bowl-like opening towards the stroma, which has a maximum width of ∼ 7 nm on the *cis*-side of the membrane. In combination with its height of ∼ 5 nm, we calculated a cavity volume of ∼ 140 nm³ (see Materials and Methods for details), which appears sufficiently large to accommodate the folded Tat substrates during membrane transport (Table 1). On the lumenal (*trans-*)side of the membrane, the hydrophilic loops between TMH1 and TMH2 as well as between TMH3 and TMH4 of all three TatC subunits overlap each other (Fig. 1B), providing a kind of lens shutter capable of sealing the complex towards the lumenal space and thus preserving the integrity of the membrane potential.

**Figure 1:**
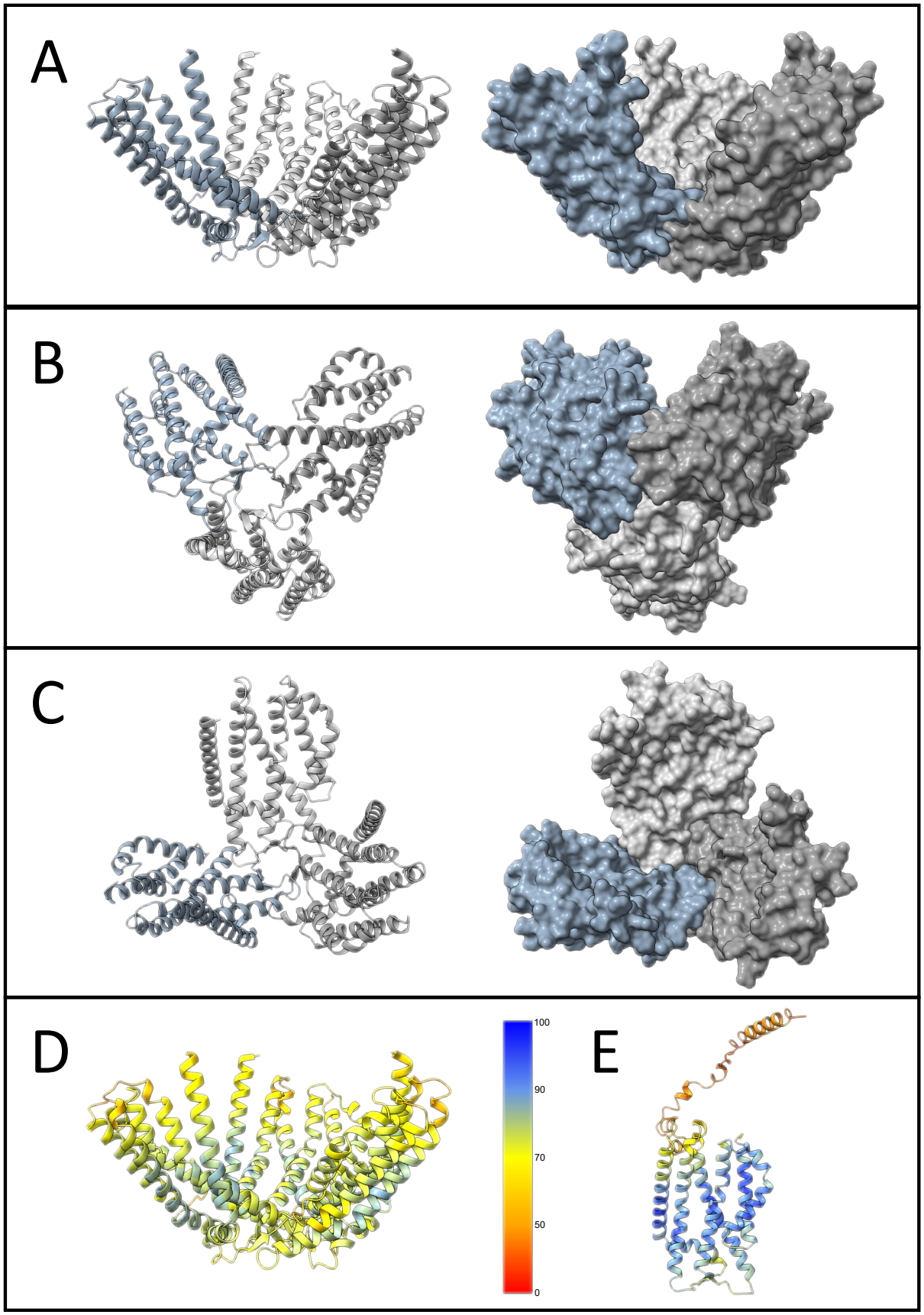
AlphaFold 3 (AF3) prediction of the trimeric TatC_3_ structure of pea thylakoids. (A–C) Cartoon (*left*) and surface representation (*right*) of the TatC_3_ complex from *Pisum sativum* shown in side **(A)**, bottom **(B)**, and top view **(C)**. The three individual TatC subunits are displayed in different shades of grey to distinguish their relative positions within the assembly. (**D)** Cartoon of the TatC_3_ complex shown in **(A),** given as a pLDDT-colored representation indicating the local confidence values of the prediction. **(E)** Cartoon representation of a complete single TatC molecule using the pLDDT color code, highlighting the flexible or less confidently predicted regions given in orange that were omitted from the trimer representations shown in **(A – D)**.

**Table 1:** Volume of the folded Tat passenger proteins.

| Substrate | Volume<sup>1</sup> |
|---|---|
| OEC 16 | 22nm<sup>3</sup> |
| OEC 23 | 25nm<sup>3</sup> |
| GFOR | 62nm<sup>3</sup> |
| EGFP | 38nm<sup>3</sup> |
| SufI | 68nm<sup>3</sup> |

<sup>1</sup> For the calculation of the volumes, data available in the UniProt database were used.

To critically assess the biological significance of the predicted structure and gain insight into the biophysical characteristics, we performed atomistic molecular dynamics simulations (MDS). For this purpose, the predicted TatC_3_ complex was inserted in three repetitions into independently generated thylakoid-lipid membrane bilayers in aqueous environments, and subsequently equilibrated (Fig. 2A). These setups were simulated for 500 ns at 20°C using GROMACS 2024.4. Across all simulations, the backbone root mean square deviation (RMSD) of TatC, lacking the highly dynamic unstructured N-terminal 33 amino acid residues, rose steeply at the beginning, while the membrane was still relaxing after the insertion of the protein complex (see also suppl. Fig. S1). After 100 ns the trend stabilized, while the maximum RMSD difference of ∼ 0.3 nm (Fig. 2B, run 2: 100 ns vs. 500 ns) is moderate relative to the size of the complex. This indicates that the predicted structures remained overall robust along the chosen timescale. Conformational changes were essentially limited to a narrowing of the bowl-shaped cavity. This is reflected by a decrease in the radius of gyration and is visible when superimposing the initial and final conformations of the trajectories (Fig. 2C). In addition, the root mean square fluctuation (RMSF) analyses calculated from 100 - 500 ns show the fluctuations of individual backbone atoms around their average positions. As expected, the highly flexible N-terminal region showed the largest mobility. Apart from this, the soluble loops on the *cis*-side were particularly dynamic, whereas rigidity increased progressively along the TMHs towards the *trans-*side. The narrowing of the complex structure is thus almost exclusively caused by movement of the *cis*-half of the complex, while the lens-shutter on the *trans*-side remains remarkably stable (Fig. 2D).

**Figure 2:**
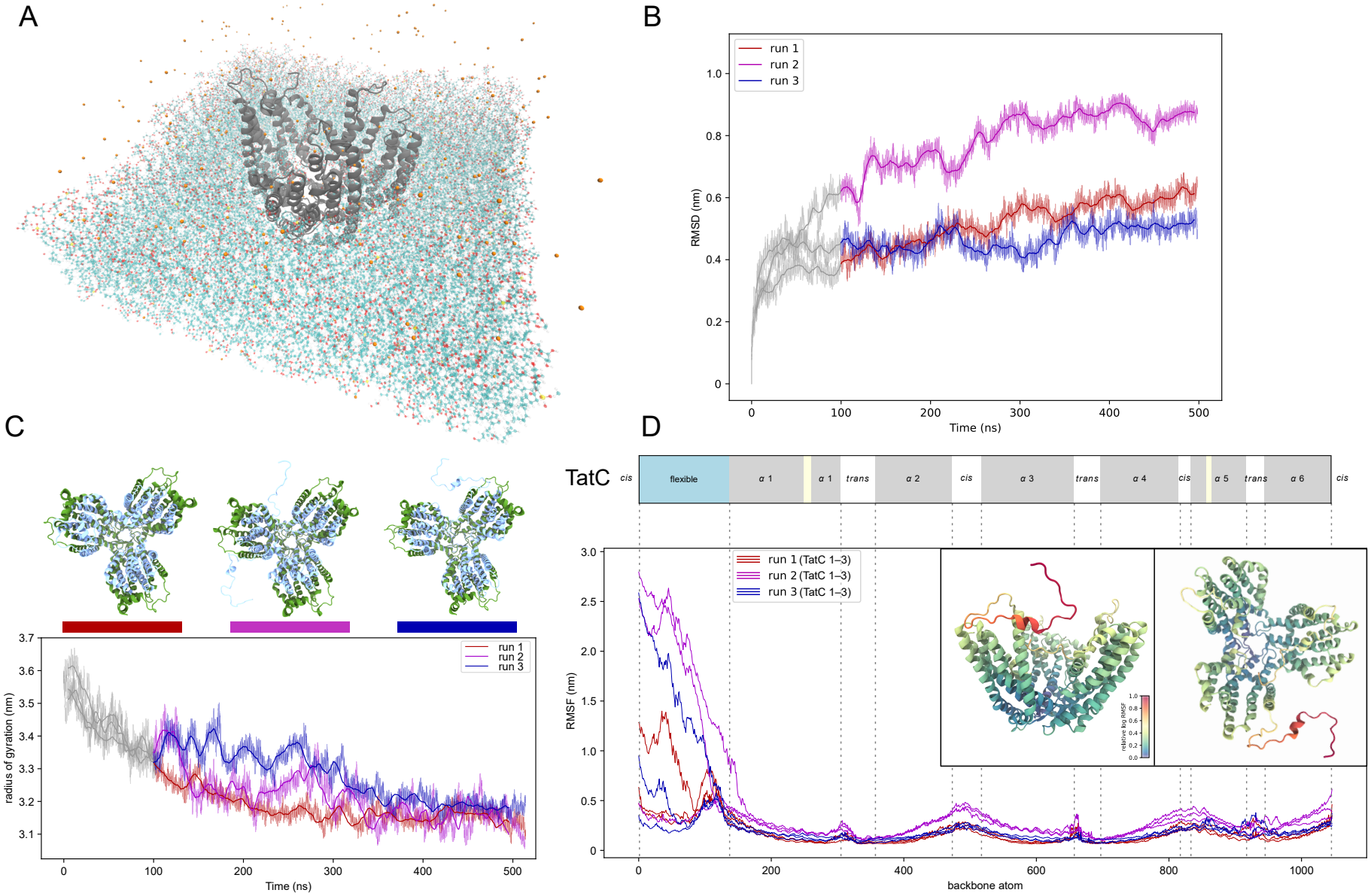
Molecular dynamics simulations (MDS) demonstrating overall stability and a *cis*-to-*trans* rigidity gradient in the predicted TatC_3_ complex of pea thylakoids. (A) Overview of a simulation setup. TatC_3_ is shown as a dark grey cartoon, ions as orange spheres, lipids as white/red/yellow/cyan ball-and-stick representation; water is omitted for clarity. **(B)** Protein backbone RMSD plotted against simulation time using the initial state as reference. Three independent simulation setups using the same predicted TatC_3_ complex were performed. The highly dynamic N-terminal 33 residues were omitted from RMSD calculation. The initial 100 ns are treated as extended equilibration (grey). **(C)** Upper row: superposition of initial (0 ns, *green*) vs. final (*light blue*) states from each simulation run. Lower row: radius of gyration of the protein complex plotted against simulation time. (**D)** RMSF plotted across backbone atom index for each individual TatC, illustrating local flexibility. The bar scheme and dashed lines highlight which TatC domain corresponds to which x-axis region. The N-terminal stretch which was removed for RMSD calculation is labeled as “flexible”, α1-6 correspond to transmembrane helices 1-6, *cis/trans* to soluble loops, helix kinks are shown in light yellow. The initial 100 ns were omitted from analysis. Inset: Final TatC_3_ complex conformation from run 3 colored by the log-transformed, maximum normalized RMSF values, viewed from side (*left*) and top (*right*).

In run 2, the increase and maximum value of RMSD was higher than in runs 1 and 3, while the radius of gyration was similar in all runs. Careful examination of the RMSF data (Fig. 2D) shows that the highest observed fluctuations belong to all three TatC proteins in this run, especially in the *cis*-regions. However, the overall arrangement of the transmembrane helices is well conserved (Fig. 2C), and these additional movements likely represent reversible conformational states.

Furthermore, we computed a volumetric map of the time-averaged water density over the trajectory to assess whether the lens-shutter is leak-proof (Fig. 3). Although the complex allows a pronounced influx of water molecules from the *cis*-side deep into the central cavity, which causes an effective thinning of the hydrophobic barrier, diffusion of not even a single water molecule across the lens-shutter could be observed during all simulations (Fig. 3). This demonstrates that, despite the unusually high accessibility of water, the lens-shutter structure remains impermeable and is thus able to maintain the membrane gradients.

**Figure 3:**
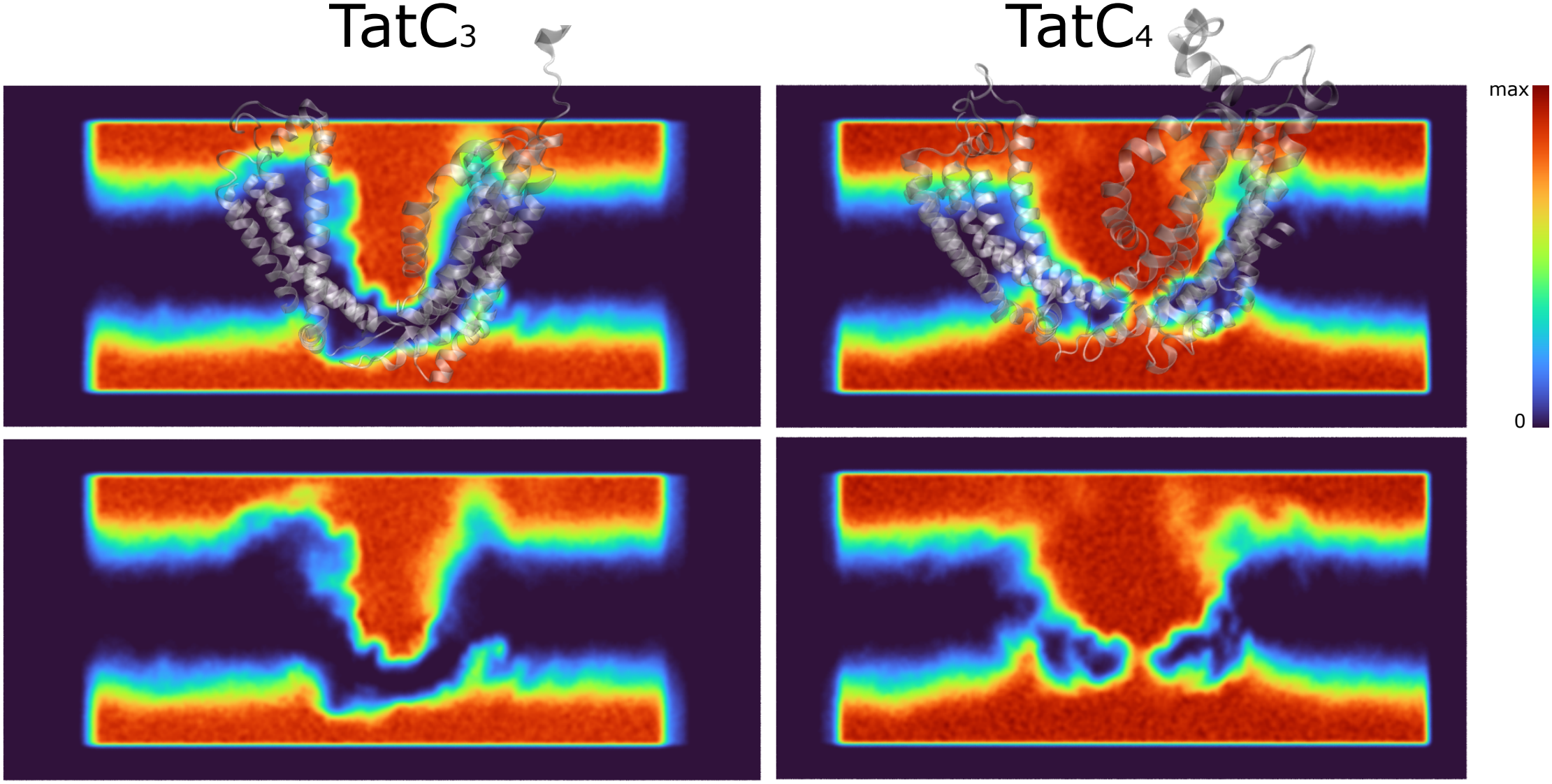
Water density distribution in molecular dynamics simulations of predicted TatC_3_ and TatC_4_ complexes from pea thylakoids. Time-averaged water density was calculated from per-frame volumetric maps of water occupancy and is shown for a predicted TatC_3_ complex (run 2, see Fig. 2) and a predicted TatC_4_ complex (single run only). Single volume slices are shown, which were centered on the complex apex. *Upper row* – protein complexes additionally visualized in transparent light grey; *lower row* – proteins omitted for clarity; *left column* – TatC_3_ complex; *right column* – TatC_4_ complex. The relative density is color-coded by a rainbow spectrum, with *dark blue* representing low and *dark red* representing high values.

### Prediction of alternative higher-order TatC structures

Although the biochemical data (Reimers et al., 2025) and the cryo-EM reference from bacterial systems (Zhao and Sazanov, 2026; Deme et al., 2026) clearly support the proposed trimeric complex, we have also modeled for comparison alternative oligomeric structures of TatC. The tetrameric assembly (TatC_4_) shows a bowl-like architecture similar to that of the trimeric complex but with an even larger opening towards the stroma (∼ 8 nm in diameter, suppl. Fig. S2A,C). However, in this case the TatC subunits are spaced further apart from each other even on the lumenal side, giving rise to a permanent opening with a diameter of ∼ 1.4 nm (suppl. Fig. S2B,C). MDS showed that this opening is sufficiently large to enable free diffusion of water molecules at a large scale (Fig. 3), which would prevent the formation and maintenance of the thylakoidal proton gradient and contradicts the functional requirements. Due to this biological implausibility, we did not carry out any further analysis on the TatC_4_ simulation data.

AF3 prediction of potential pentameric and hexameric TatC complexes did not yield any biologically meaningful structures. While the pentameric assembly (TatC_5_) resembles that of the tetramer with an additional TatC subunit standing upright within the bowl (suppl. Fig. S3A), the hexameric model (TatC_6_) can be best described as two TatC_3_ trimers stacked on top of each other, which could not be fully accommodated into a lipid bilayer though (suppl. Fig. S3B). Thus, solely the trimeric TatC_3_ complex matches the structural prerequisites that are necessary for protein translocation while also ensuring the maintenance of membrane integrity as well as the membrane potential, which are essential for the function of the thylakoid membrane.

### How does TatB fit into the trimeric TatC_3_ complex?

Biochemical data suggest that the TatB and TatC subunits are present in TatBC receptor complexes in approximately equimolar amounts (Mori et al., 1999; Mori et al., 2001; Jakob et al., 2009; Reimers et al., 2025). Thus, in a trimeric TatC_3_ core complex, three binding sites for TatB should be available. In fact, in AF3 predictions of a TatB_3_C_3_ complex as shown in Fig. 4, the relatively short N-terminal transmembrane helix of each TatB subunit fits well into the wedge-shaped gap between two individual TatC proteins of the TatC_3_ core complex, showing close connection to helix TMH5 of one of the two neighboring TatC subunits. It should be noted that essentially the same structure was observed in the cryo-EM analyses of TatBC complexes from *E. coli* that were published recently (Zhao & Sazanov, 2026; Deme et al., 2026). Comparison of the AF3 predictions for the thylakoidal TatC_3_ and TatB_3_C_3_ complexes showed that the incorporation of the TatB subunits pulls TMH1 and TMH2 of the neighboring TatC molecule towards the membrane-integral helix of TatB.

**Figure 4:**
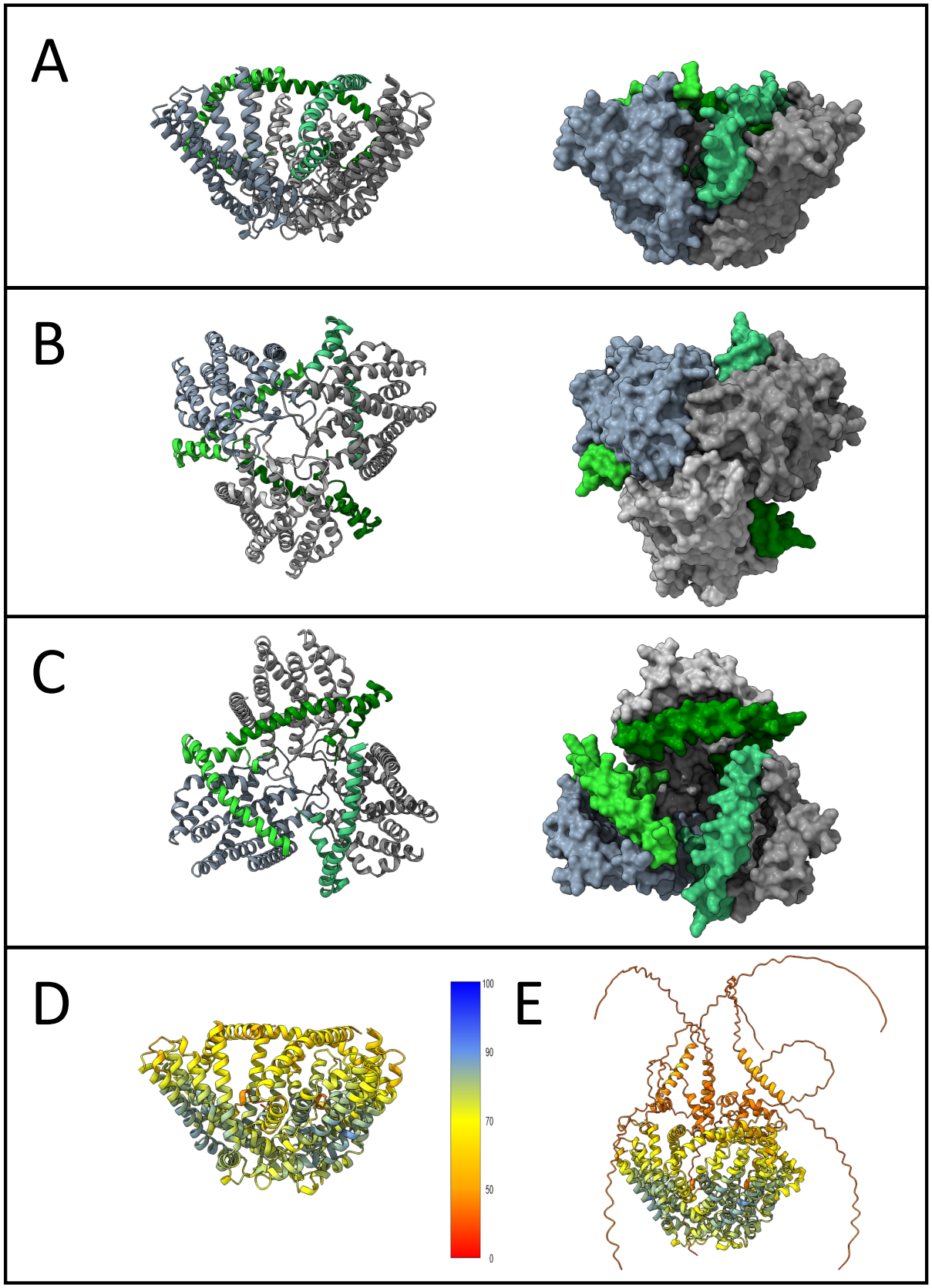
AF3 prediction of the thylakoidal TatB_3_C_3_ complex from pea. **(A–C)** Cartoon (*left*) and surface representation (*right*) of the TatB_3_C_3_ complex from *Pisum sativum* shown in side **(A)**, bottom **(B)**, and top view **(C)**. The three protomers of TatB are given in different green tones to visualize their positioning in the cavities of the TatC trimer. **(D)** Cartoon of the TatB_3_C_3_ complex shown in **(A),** given as a pLDDT-colored representation indicating the local confidence values of the prediction. **(E)** Cartoon of the TatB_3_C_3_ complex as shown in **(D)** but comprising also the N- and C-terminal unstructured regions that are not displayed in the other panels. For further details, see the legend to Figure 1.

As a result, the wedge-shaped gap between two TatC subunits is contracted leading to a minor lateral closure of the entire bowl-like structure compared to TatC_3_ only (Fig. 4A). In contrast to the transmembrane helices of the TatB subunits, their hinge regions show only a low confidence score in the AF3 predictions (Fig. 4D). This is in line with their presumed dynamic nature which would allow the amphipathic helices and C-terminal hydrophilic domains to change their positions on the *cis-*side of the membrane. On the one hand, they might extend into the stromal phase, where they could potentially help to recruit Tat substrates to be transported. On the other hand, they could serve as a kind of lid covering the bowl from the stromal side, e.g., after incorporation of a Tat substrate. Unfortunately, such dynamic processes cannot be displayed by static prediction tools like those provided by AlphaFold (but see MDS analyses below). In fact, the C-terminal regions of the TatB proteins could not even be resolved into precise structures within the complex and were instead only randomly distributed with a very poor score (plDDT <50) (Fig. 4E). Nevertheless, these domains were included in all our calculations but were omitted from the visualizations presented here for the sake of clarity.

An exemplary TatB_3_C_3_ complex was further analysed by MDS for at least 410 ns, carried out as described above for the TatC_3_ complexes. For the calculation of the protein backbone RMSD, the highly dynamic N-terminal region of TatC was again omitted. The RMSD across the trajectory shows a trend towards saturation, suggesting overall stability and a near-equilibrium conformational state under our simulation conditions (Fig. 5A). Compared to the TatC_3_ complex, the curves appear to plateau earlier, reflecting the increased protein–protein contacts mediated by TatB, particularly within the gaps between TatC subunits. This likely leads to two effects: firstly, AlphaFold predicts an already more compact and presumably more energetically favorable conformation, which precludes the bowl-narrowing movement observed for the TatC-only complex; secondly, the added rigidity slows conformational kinetics within the simulated timescale. The radius of gyration shows a similar trend: it drops sharply at the beginning and then levels off, declining only slightly after 100 ns (Fig. 5B).

**Figure 5:**
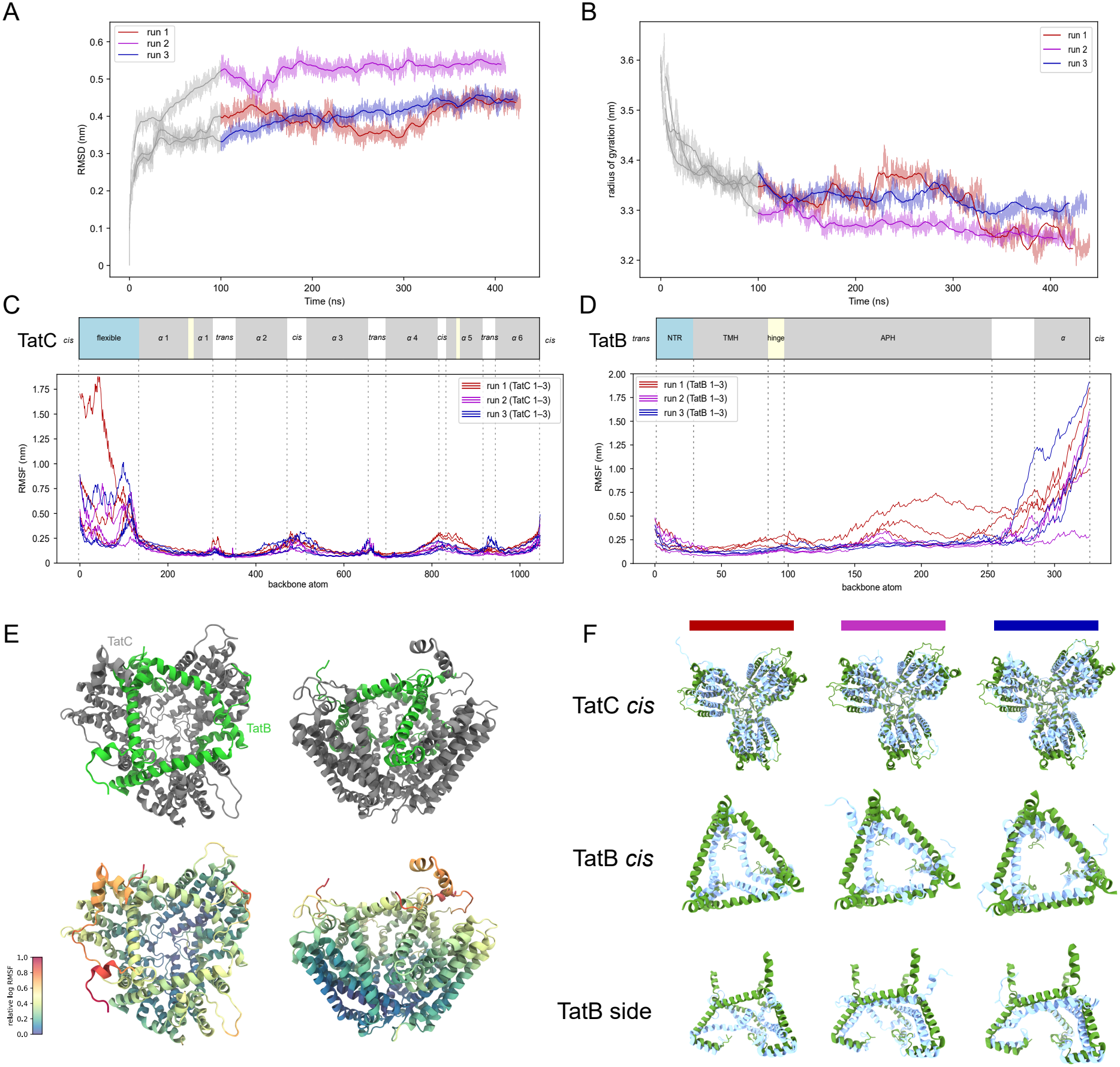
Conformational characteristics of a predicted pea thylakoid TatB_3_C_3_ complex in MD simulations. **(A)** RMSD plotted against simulation time for three independent setups with the same TatB_3_C_3_ complex. **(B)** Radius of gyration plotted against simulation time. **(C)** RMSF plotted for each backbone atom of every TatC: *flexible* – N-terminal 33 amino acids (removed for RMSD calculation); *α1-6* – transmembrane helices 1-6; *cis/trans –* soluble loops; *light yellow boxes* – helix kinks. **(D)** RMSF plotted for each backbone atom of every TatB: *NTR* – N-terminal region, *TMH* – transmembrane helix, *hinge* – hinge region, *APH* – amphipathic helix, *α* – C-terminal soluble helix preceded by an unstructured part (*unlabeled*). **(E)** *Upper row*: final TatB_3_C_3_ complex conformation from run 3 viewed from *cis* (*left*) and side (*right*), TatC – grey, TatB green. *Lower row*: same as above but colored by the log-transformed, maximum normalized RMSF values. **(F)** Superposition of initial (*green*) vs. final states (*light blue*) from each simulation run showing TatC_3_ from *cis* (*top row*), TatB_3_ from *cis (middle row),* and TatB_3_ from the side (*bottom row*). For further details, see the legend to Fig. 2.

The distribution of flexibility across the TatC backbone atoms resembles that of the TatC_3_ core: a highly dynamic N-terminal region, intermediately flexible *cis*-loops, and notably rigid *trans*-domains (Fig. 5C,D). An effect of TatB on the local flexibility of the interacting TatC domains cannot be clearly inferred from our data – possibly because the structure is already sufficiently rigid that its conformational dynamics cannot adequately be sampled using atomistic simulations and/or a 400 ns timescale. The RMSF distribution of TatB roughly follows the same *cis-*to*-trans* rigidity gradient observed for TatC: the N-terminal region is only slightly dynamic, while the transmembrane helix, the hinge region, and the first portion of the amphipathic helix show almost no fluctuation. The second half of the amphipathic helix is on average more flexible, with a few markedly dynamic outliers, and the C-terminal region is the least constrained of all (Fig. 5D, E). A slight inward movement of the TatC *cis-*regions, reminiscent of the TatC_3_ complex, can be observed here. The TatB transmembrane helices largely remain fixed in place, whereas the amphipathic helices tend to shift towards the *trans* side and/or the center of the complex, bending either at the hinge or through an intra-helical kink (Fig. 5F). This tendency to move inward rather than upward or radially outward is in line with the “lid on the bowl” model, which might help in the interaction with the substrate in a later stage of the transport process.

### Structure of Tat complexes from bacterial systems

In order to evaluate the general significance of the trimeric structure predicted for the thylakoidal TatBC complex, we have also analyzed the Tat receptor complexes from two model bacteria, *B. subtilis* and *E. coli*, with the AF3 program. The latter served furthermore as an internal control for the quality of the prediction tools used here, since its structure was recently clarified also by cryo-electron microscopy (Zhao and Sazanov, 2026; Deme et al., 2026). Both, cryo-EM analysis and AF3 prediction, show a bacterial TatBC structure that is principally identical to its thylakoidal ortholog. It consists of a trimeric TatC_3_ core with three intervening TatB subunits and shows a bowl-like structure with a prominent opening to the (cytosolic) *cis-*side of the membrane, which is again covered by the amphipathic helices of TatB (Fig. 6B). On the (periplasmic) *trans*-side of the membrane, the opening is sealed by the tightly interlocking loops of the TatC “lens shutter”, like in the thylakoidal Tat complex (Fig. 6A). However, TatB_3_C_3_ of *E. coli* appears more tightly packed, since TMH5 and TMH6 of all three TatC subunits are considerably more oriented towards the interior of the bowl.

**Figure 6:**
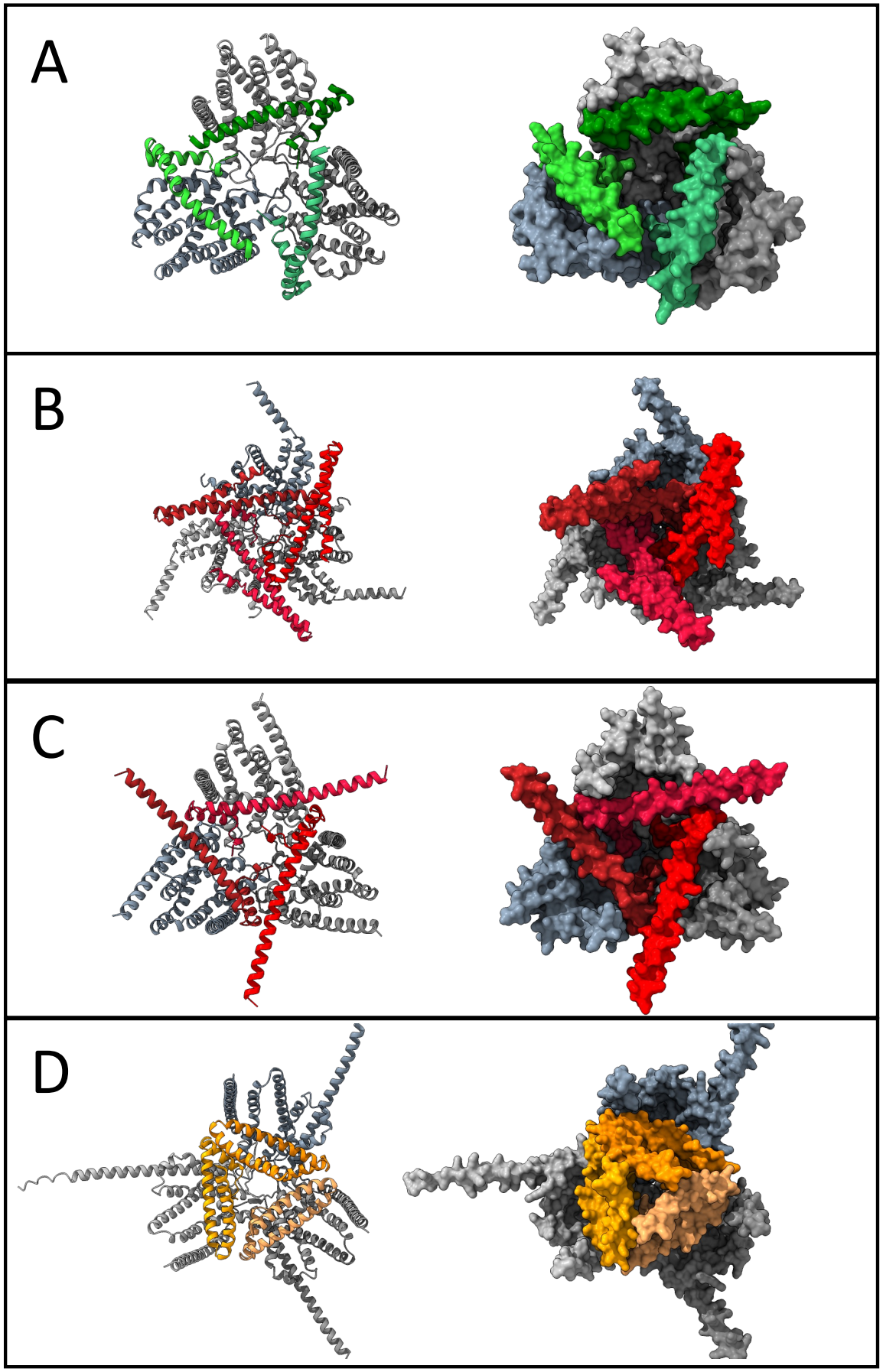
Comparison of predicted Tat complexes from thylakoids, bacteria, and plant mitochondria. **(A)** Thylakoidal TatB_3_C_3_ complex with TatC subunits shown in *grey* and TatB subunits in *green tones*. **(B)** *Escherichia coli* TatB_3_C_3_ complex with TatB subunits shown in *red tones*. **(C)** *Bacillus subtilis* TatAy_3_Cy_3_ complex with TatA subunits shown in *red tones*. **(D)** Mitochondrial TatB_3_C_3_ complex from *Arabidopsis thaliana* with TatB subunits shown in *orange-yellow tones*. For further details, see the legends to Figures 1 and 4.

Remarkably, also the Tat complexes from *B. subtilis* have apparently a largely similar structure despite the fact that in this Gram-positive bacterium TatB is lacking and TatA is assumed to be bifunctional, i.e., taking over the roles of both, TatA and TatB (Jongbloed et al., 2004). In line with the fact that the genes for the two Tat subunits were duplicated (*tat*C) or even triplicated (*tat*A) in *B. subtilis*, two distinct Tat translocases with different substrate specificity have been described (TatAyCy, TatAdCd; Goosens et al., 2014). AF3 predictions of homotrimeric TatCy_3_ and TatCd_3_ complexes show again the same bowl-like structure as described above, and also the calculation of a trimeric TatAy_3_Cy_3_ complex yields a core structure that is essentially identical to that of the corresponding thylakoidal TatB_3_C_3_ complex (Fig. 6C).

### The Tat complex of plant mitochondria

Unlike in yeast and animals, which have evolved an independent system for the membrane transport of folded proteins named Bcs1 (Wagener et al., 2011), mitochondria of plant cells possess a Tat machinery which is principally comparable to that of its thylakoidal counterpart (Carrie et al., 2016; Petrů et al., 2018). It consists of a TatC protein, which is encoded in the mitochondrial genome (orfX, Braun and Schmitz, 1999), and a nuclearly encoded mitochondrial TatB subunit that was identified based on its structural resemblance to TatB from chloroplasts (Schäfer et al., 2020). Predicting the putative trimeric mitochondrial TatB_3_C_3_ complex by AF3 yields principally the same bowl-like architecture predicted for all the other Tat receptor complexes analyzed here (Fig. 6D), though with a lower score. Like in *E. coli*, TMH5 and TMH6 are oriented more towards the interior of the bowl, while TMH1 is considerably longer and seems to protrude even out of the membrane into the matrix.

### Substrate binding to the thylakoidal TatB_3_C_3_ complex

The potential binding of Tat substrates to the thylakoidal TatB_3_C_3_ complex is difficult to predict by AlphaFold, as any interaction between the folded passenger and the Tat complex is of only temporary nature. In contrast, the signal peptide exhibits a stable interaction with the complex (Reimers et al., 2025), which led us to model, by way of example, the binding of the signal peptide of the OEC16 precursor protein to the TatB_3_C_3_ complex. Such calculations revealed the specific docking of the Tat signal peptide on the *cis-*side of the complex, in close proximity to TMH1 and TMH2 of TatC as well as to the TMH of TatB (Fig. 7A,C), which corresponds well to the cross-linking/cryo-EM data of Alami et al., 2003 and Zoufaly et al., 2012. The folded passenger protein, namely mature OEC16, was positioned by AF3 right on top of the TatB_3_C_3_ complex (Fig. 7B).

**Figure 7:**
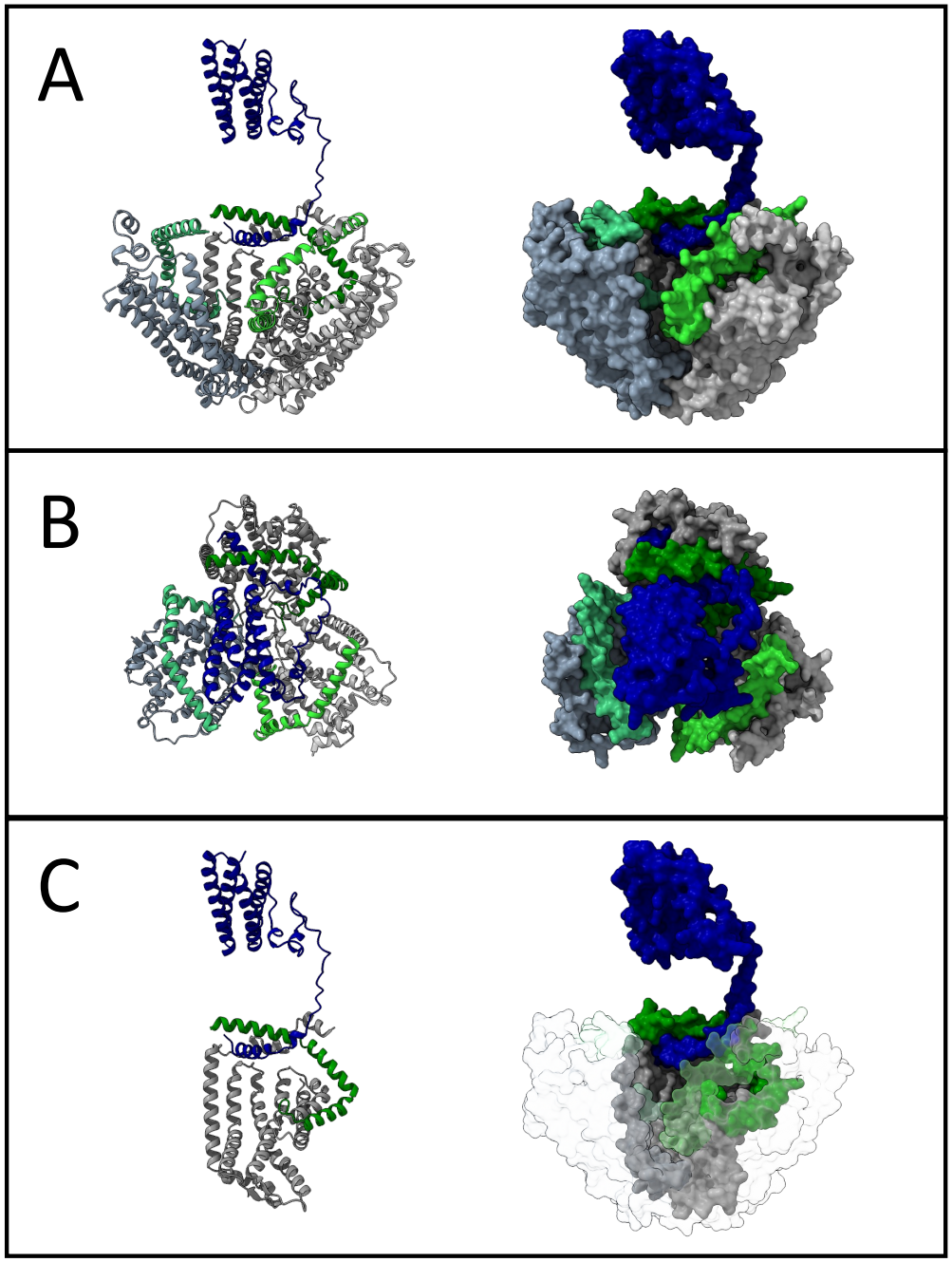
AF3 prediction of the thylakoidal TatB_3_C_3_ complex having one Tat substrate bound. **(A–C)** Cartoon (*left*) and surface representations (*right*) of the TatB_3_C_3_ complex with a bound Tat substrate shown in blue from side **(A)** and top view **(B)**. **(C)** A close-up view of one TatBC protomer with bound substrate, showing the positioning of the Tat signal peptide at its binding site within the TatBC interface. For further details, see the legends to Figures 1 and 4.

Given the symmetrical trimeric architecture of the TatB_3_C_3_ complex, three potential binding sites are principally available for the substrate proteins, i.e., substrate binding might take place simultaneously at each of the three presumed binding sites of the trimeric complex. However, this is only possible if the unstructured polar region downstream of the hydrophobic domain of the signal peptide is sufficiently long to provide enough flexibility to position three folded substrate proteins on the *cis-*side of the TatB_3_C_3_ complex without them interfering with one another. Moreover, the cryo-EM data of Zhao and Sazanov (2026) indicated that at most two Tat substrates could bind at the same time to the receptor complex because one of the substrate molecules would actually occupy two binding sites. And even in this scenario, the actual membrane translocation will probably take place only one after the other due to the limited volume of the bowl-like opening of the TatB_3_C_3_ complex (see Discussion).

### What about TatA?

While the basic structure of all trimeric Tat receptor complexes analyzed here, irrespective of being TatA_3_C_3_ or TatB_3_C_3_, is apparently largely conserved throughout all systems, the structure of the active Tat translocase remains enigmatic. In TatABC systems, like in thylakoids and *E. coli*, TatA is essential for the actual membrane translocation step. Yet, it is still a matter of debate how this activity is provided.

Since long, it was speculated that binding of the Tat substrate to the TatBC receptor complex might induce the assembly of an adjacent homo-oligomeric TatA pore which is adapted in size to the size of the substrate to be transported (e.g., Gohlke et al., 2005; Palmer and Berks, 2012). This model was revived in a recent publication (Brüser and Sanders, 2026) presenting the AlphaFold prediction of a pore-like ring structure which consists of 24 TatA molecules of *E. coli* having their N-terminal transmembrane helices embedded within the lipid bilayer. However, when performing such predictions with TatA molecules from pea thylakoids, we did not obtain any comparable pore-like structures. Instead, repeated simulation runs yielded a series of different conformations (e.g., Fig. 8), but in none of them were the transmembrane helices arranged in a true membrane protein topology. Furthermore, all of these predictions had a very low pLDDT score (< 50) and should therefore be considered unlikely. In fact, in our hands, even the prediction scores for oligomers composed of TatA subunits from *E. coli* were consistently similarly low.

**Figure 8:**
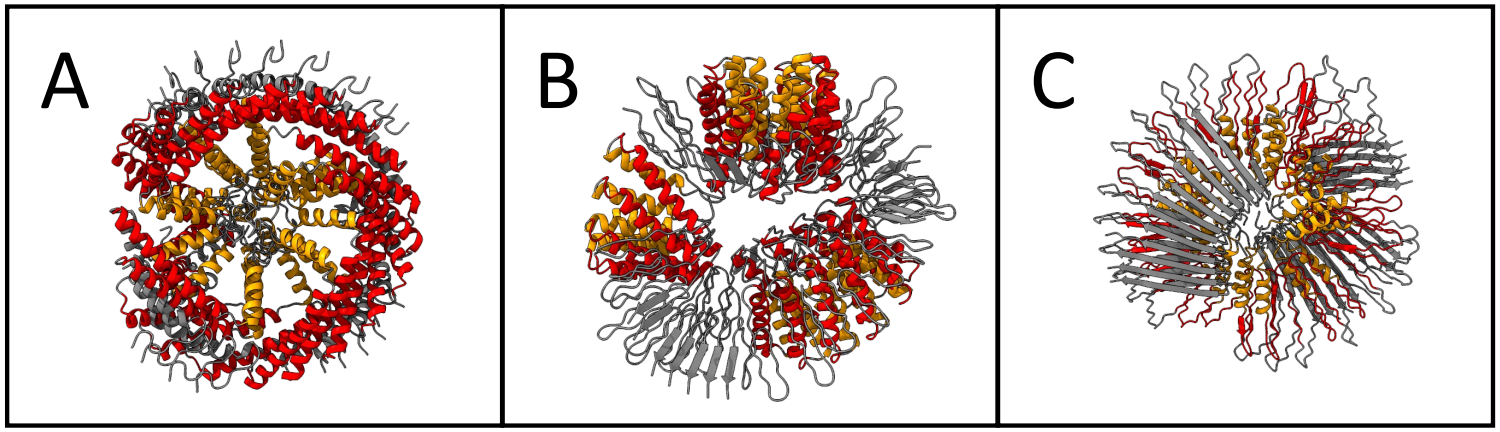
Alternative AF3 predictions for TatA_24_ oligomer assemblies of *Pisum sativum*. Three examples of alternative AlphaFold predictions showing potential assemblies of 24 TatA protomers (top views). The membrane anchors are colored in orange and the amphipathic helices in red.

As an alternative, we have examined if TatA could be predicted in stable complexes together with TatB and TatC. In fact, this is principally possible but again only with a considerably lower score than that for TatB_3_C_3_. For example, calculating a potential thylakoidal TatA_3_B_3_C_3_ complex, in which the TatA membrane anchors are aligned alongside those of TatB expanding the lid-like structure on the *cis-*side of the complex (suppl. Fig. S4), the calculation score is not only very low for TatA (pLDDT ∼ 50) but also reduces the score for TatB (from 75 to < 65), which qualifies this structure as unlikely. In a second example, we have calculated a potential TatA_1_B_2_C_3_ complex, in which one TatB subunit of the TatB_3_C_3_ complex is replaced by TatA (Fig. 9), to take into account the temporary substitution of a TatB subunit by TatA during the transport process suggested by Habersetzer et al. (2017). In this case, the overall pLDDT score is better but still worse than that of TatB_3_C_3_.

**Figure 9:**
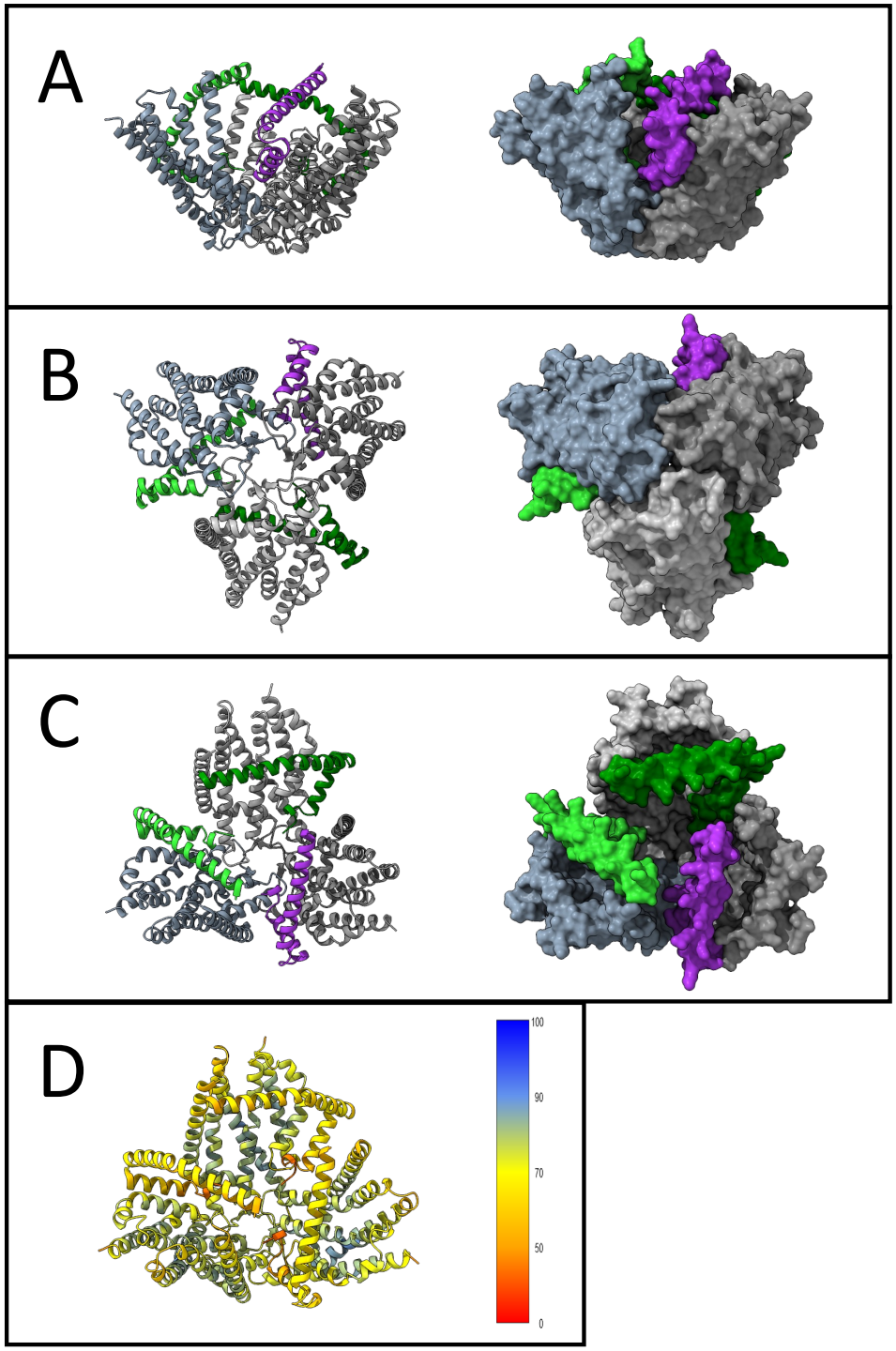
Predicted AF3 model of a putative thylakoidal TatA_1_B_2_C_3_ complex. **(A–C)** Cartoon (*left*) and surface representations (*right*) of a putative thylakoidal TatA_1_B_2_C_3_ complex shown in *side* **(A)**, *bottom* **(B)**, and *top view* **(C)**. TatC is colored in different shades of *grey*, TatB in *green tones*, and TatA in *purple*, illustrating the replacement of one TatB protomer by TatA. **(D)** pLDDT-colored representation of the same TatA_1_B_2_C_3_ complex, highlighting the local confidence across the assembly and showing the unstructured N- and C-terminal regions. For further details, see the legends to Figures 1 and 4.

Hence, structural data are apparently not sufficient to finally solve the role of TatA in the actual translocation process. Instead, functional analyses, such as reconstitution experiments as performed by Dabney-Smith et al. (2003) and Hauer et al. (2013), are required.

## Discussion

### Structure of Tat complexes in different systems

While the mechanism of Tat-dependent protein transport and the role of TatA is still a matter of debate, the principle requirement for an integral hetero-oligomeric Tat receptor complex is widely accepted. One important outcome of our analysis is a remarkable structural conservation observed for such Tat receptor complexes, irrespective of whether they were taken from Gram-positive or Gram-negative prokaryotes, or from plant organelles of endosymbiotic origin (Fig. 6). Despite some differences in detail, the Tat receptor complex consists in all instances of a membrane-integral trimeric TatC core (TatC_3_) which shows a bowl-like opening towards the (plasmatic) *cis-*side of the membrane. Towards the (non-plasmatic) *trans-*side of the membrane the complex is sealed by a kind of lens-shutter (Fig. 3, *left*) that is provided by the hydrophilic loops connecting TMHs 1/2 and 3/4 of all three TatC units (Fig. 1B). In the functional receptor complex, the TatC_3_ core is supplemented with three TatB subunits (Fig. 6) that are situated with their N-terminal transmembrane helices within the wedge-shaped gaps between two individual TatC proteins (Fig. 4). In some systems (e.g., *B. subtilis*), three TatA proteins are found instead (Fig. 6C). This common structure, as predicted by AF3, is essentially identical to that of the recently published cryo-EM structures of Tat complexes isolated from *E. coli* (Zhao and Sazanov, 2026; Deme et al., 2026).

### The role of the bowl

One remarkable and unique structural feature of all these Tat complexes is the bowl-like opening towards the *cis-*side of the membrane. For the thylakoidal TatB_3_C_3_ complex, its volume was calculated to ∼ 140 nm³ (see Materials and Methods for details), which should be of sufficient size to accommodate globular structures up to ∼ 100 nm³ (suppl. Fig. S5). Considering the size of the Tat substrates known to date (Table 1), it appears reasonable to assume that at some point of the transport process the folded passengers are completely embedded within this bowl. However, such accommodation is probably only of temporary nature because the bowl has a largely hydrophobic inner surface which avoids binding to the mostly hydrophilic surface of the folded passenger proteins and thus prevents long-term interaction (see below).

Yet, if the incorporation of the transport substrate within the bowl is an obligatory step in the transport process, it will have several consequences. Firstly, although the dimensions of the bowl exceed those of all Tat substrates known to date (Table 1), it still determines a size limit to be obeyed. This is particularly important for special cases like the hitchhiker transport described for bacterial nickel-containing hydrogenases, which consist of two subunits, a small subunit comprising a Tat signal peptide and a large, nickel-binding subunit being devoid of any transport signal. Neither of the two subunits can be transported alone, and it was concluded that membrane transport into the bacterial periplasm must take place in the assembled, heterodimeric form (Rodrigue et al., 1999). A second example is GFOR, for which transport in tetrameric form has been discussed (Nurizzo et al., 2001), which now appears rather unlikely though, because the size of the tetramer (∼ 248 nm^3^) would by far exceed the dimensions of the bowl.

A third case, though somewhat different, is the transport behavior of the complex chimeric Tat substrate 16/23-EGFP, which comprises the Tat signal peptide of OEC16 and the two independently folded passenger proteins OEC 23 and EGFP. In *in thylakoido* transport assays, this chimera can be fully translocated across the thylakoid membrane but shows a transport intermediate with the two passenger proteins situated on two different sides of the thylakoid membrane (Fan et al., 2010). Apparently, in this case, membrane transport takes place in a stepwise manner, with the passenger protein next to the signal peptide (OEC 23) being transported first, while the C-terminal passenger (EGFP) remains longer on the *cis-*side of the membrane and is transported only in a subsequent, independent step. This scenario can be nicely explained by the size limits of the bowl because the two passengers would not have enough space within the cavity to be incorporated at the same time.

Finally, this scenario might also explain the transport characteristics of the chimeric 16/33 protein, which consists of the Tat signal peptide of OEC16 fused to mature OEC33, a protein that in combination with its native signal peptide, is transported in an unfolded conformation by the Sec pathway across the thylakoid membrane (Hulford et al., 1994). When translocated by the Tat pathway instead, only a subset of the proteins is fully translocated into the thylakoid lumen, while a certain proportion always gets stuck within the membrane. It was hypothesized that this is caused by a mildly hydrophobic segment followed by numerous charged residues within the OEC33 passenger, which could interrupt the translocation process (Dittmar et al., 2014). This scenario might well be explained by the hydrophobic surface of the TatB_3_C_3_ bowl, because the OEC33 passenger will probably not assume its native structure upon accommodation in the bowl but will probably be embedded largely randomly. In those instances where the hydrophobic segment is coincidentally exposed on the surface, interaction with the hydrophobic bowl would take place and lead to transport abortion, while in the case of a hydrophilic surface of the passenger, full translocation could be expected.

### Mechanism of Tat-dependent membrane transport

In view of these observations, it appears unlikely that a Tat passenger protein, after being embedded in the bowl and thus having passed already half of the lipid bilayer (Fig. 3), would again be released on the *cis*-side of the membrane to be transferred to a TatA pore which then would facilitate the actual membrane transport. Instead, after accommodation of the passenger within the bowl, complete membrane translocation requires only the opening of the complex on the *trans*-side of the membrane and the simultaneous closure and, thus, sealing of the *cis*-oriented opening of the bowl with a kind of lid. Such a lid could well be provided by the amphipathic helices and hydrophilic domains of the three TatB subunits of the TatB_3_C_3_ complex, which, due to their flexible hinge regions (Figs. 4E, 5F), can easily change their position on the *cis*-side of the membrane. In addition, these domains might even exert some pushing force upon the substrate in order to support the transport process.

Release of the substrate on the *trans*-side of the membrane might either take place by opening of the complex at the lens shutter or, alternatively, *via* the gap between neighboring TatC molecules, which show only few interactions in the complex scaffold (e.g., Fig. 4). In either case, however, considerable conformational changes within the complex are required, which probably depend on the proton motive force as the energy source and some kind of co-enzymatic activator function exerted, for example, by TatA.

A number of observations support this scenario: Firstly, it explains the robust biochemical isolation of the TatB_3_C_3_ complex (Reimers et al., 2025), suggesting its role as a stable structural entity that can maintain membrane integrity during transport. Secondly, TatA appears to function as a molecular trigger rather than a structural channel component because both, quantitative Western analyses (Jakob et al., 2009) as well as functional assays (Hauer et al., 2013), have demonstrated that, in chloroplasts, TatA is neither present nor required in excess amounts. Instead, all these assays point to an essentially stoichiometric ratio of the three Tat subunits in thylakoids. Furthermore, TatA was also found in the chloroplast stroma and shown to be capable of replacing membrane-bound TatA in function (Frielingsdorf et al., 2008), which again argues against a TatA pore as an essential player in the transport process. And finally, in plant mitochondria, the presence of TatA seems not to be essential for Tat transport (Jessup et al., 2026), whereas in *B. subtilis* TatB is absent instead. Both of these findings strongly suggest that the membrane transport of the Tat substrate takes place *via* a structurally conserved TatB_3_C_3_ (or TatA_3_C_3_) complex that merely requires an additional trigger, such as TatA, to be activated. Based on all these considerations, we propose a working model for the mechanism of Tat-dependent protein transport that is depicted in Fig. 10.

**Figure 10:**
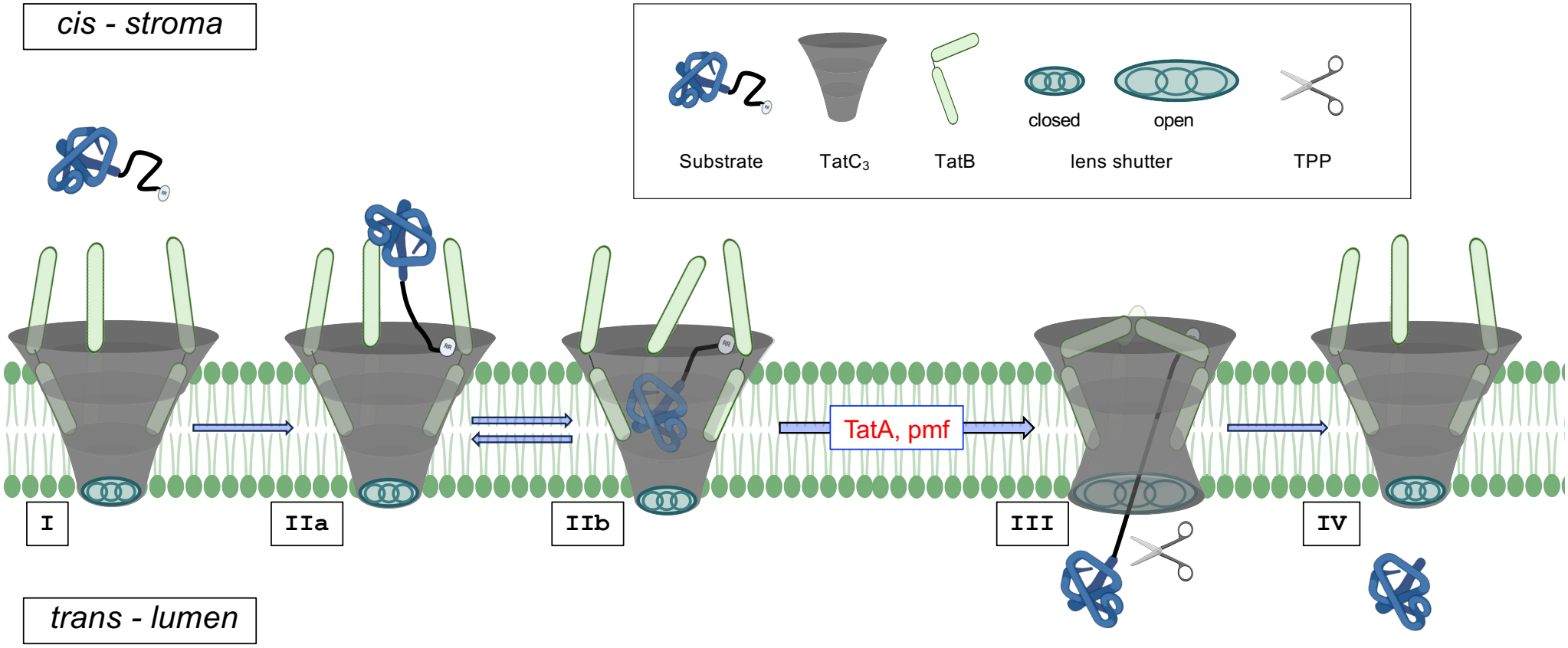
Working model of Tat-dependent protein transport. In order to translocate folded substrate proteins while maintaining the crucial proton gradient across the thylakoid membrane, we propose the following mechanism of Tat-dependent protein transport: In its resting state (**I**), the *cis*-oriented bowl-like opening of the membrane-embedded TatB_3_C_3_ complex is accessible for Tat substrates, whereas the lens shutter on the (lumenal) *trans-*side of the membrane is closed. In state **(II)**, the signal peptide of the Tat substrate has bound *via* its twin-arginine residues to the TatB_3_C_3_ complex, with the folded passenger protein situated either on the *cis-*side of the membrane (**IIa)**or accommodated within the bowl-like cavity of the complex (**IIb)**. The *opposite-pointing arrows* indicate that such positioning of the passenger protein might be reversible. In the next step, the actual membrane translocation of the Tat substrate takes place (state **III**). It requires energy, which is provided by the proton motive force (*pmf*), as well as the activation of the TatB_3_C_3_ complex, which is executed by *TatA* in a yet unknown manner. Such activation is accompanied by several conformational changes taking place in a coordinated way: (a) widening of the cavity towards the lens shutter in order to facilitate the movement of the substrate protein in *trans*-direction, (b) closure of the *cis-*oriented open bowl by repositioning of the amphipathic helices of the TatB subunits, and (c) opening of the lens shutter to release the substrate on the *trans-*side of the membrane. After proteolytic removal of the signal peptide, e.g., by the thylakoidal processing peptidase (*TPP*), the TatB_3_C_3_ complex is re-converted to the conformation of the resting state **(IV)**. For further details, see text.

## Acknowledgements

This work was supported by a grant from the Deutsche Forschungsgemeinschaft (GRK2498 - 400681449).

## Abbreviations

DGDG: digalactosyl diacyl glycerol
EGFP: enhanced green fluorescent protein
GFOR: glucose fructose oxidoreductase
MGDG: monogalactosyl diacyl glycerol
PG: phosphatidyl glycerol
pLDDT: predicted local distance difference test
RMSD: root mean square deviation
RMSF: root mean square fluctuation
SQDG: sulfoquinovosyl diacyl glycerol
Tat: Twin-arginine translocation

## suppl. Figure Legends

**suppl. Figure S1: Membrane relaxation and long-term stability of thylakoidal TatC_3_ and TatB_3_C_3_ complexes from pea.** As a consequence of the inflation of the protein in the membrane when using the membed method, the membrane expanded (measured by box area/XY dimensions) at the start of the production phase but re-equilibrated within ∼100 ns. Shown for **(A)** TatC_3_ simulations and **(B)** TatB_3_C_3_ simulations. **(C)** Run 1 of the TatC_3_ simulations was extended to 1 μs, and the radius of gyration was plotted alongside the box area to show general stability of the membrane and protein complex dimensions.

**suppl. Figure S2: AF3 prediction of a putative tetrameric TatC_4_ complex of pea. (A–C)** Cartoon (*left*) and surface representations (*right*) of a potential TatC_4_ complex from *Pisum sativum* shown in *side* **(A)**, *bottom* **(B)**, and *top view* **(C)**. The four individual TatC subunits are displayed in *different colors* to distinguish their relative positions within the assembly.

**suppl. Figure S3: AF3 prediction (side view) of putative pentameric (A) and hexameric (B) TatC structures of *Pisum sativum*.** Neither of the predicted structures would fit in size nor with respect to the orientation of their membrane anchors into a lipid bilayer of ∼ 5 nm.

**suppl. Figure S4: AF3 prediction of a potential TatA_3_B_3_C_3_ complex of pea thylakoids. (A–C)** Cartoon (*left*) and surface representations (*right*) of a potential thylakoidal TatA_3_B_3_C_3_ complex shown in *side* **(A)**, *bottom* **(B)**, and *top view* **(C)**. The three TatA subunits are displayed in *different shades of violet* to visualize their position next to the TatB subunits (given in *green*) within the cavities of the TatC trimer. **(D)** Cartoon of the TatA_3_B_3_C_3_ complex shown in **(A),** given as a pLDDT-colored representation indicating the local confidence values of the prediction. For further details, see the legends to Figures 1 and 4.

**suppl. Figure S5: Calculation of the inner volume of the bowl-like cavity of pea thylakoidal TatC_3_ complexes.** Surface representations of a predicted TatC_3_ complex from *Pisum sativum* shown in side **v**iew. **(A)** The volume of the bowl-like opening was calculated from the inner distances of the cavity (∼ 7.0 nm and ∼ 5.5 nm, respectively). For further details, see Materials and Methods. **(B)** A virtual sphere with a volume of ∼ 100 nm³ (diameter ∼ 5.8 nm, shown in *blue*) is placed within the bowl-like cavity.

---

**suppl. Table S1:** Lipid composition of the simulated thylakoid membrane in both the upper and lower leaflets (van Eerden et al., 2015; Pogozheva et al., 2022).

| **Lipid** | **Tail 1** | **Tail 2** | **Proportion** |
|---|---|---|---|
| YPPG | 16:1(3E) | 16:0 | 5 % |
| YLiPG | 16:1(3E) | 18:3(9Z,12Z,15Z) | 10 % |
| DGDG-PLE | 16:0 | 18:3(9Z,12Z,15Z) | 5 % |
| DGDG-DI | 18:3(9Z,12Z,15Z) | 18:3(9Z,12Z,15Z) | 25 % |
| MGDG-PLE | 16:0 | 18:3(9Z,12Z,15Z) | 5 % |
| MGDG-DI | 18:3(9Z,12Z,15Z) | 18:3(9Z,12Z,15Z) | 35 % |
| SQDG-PLE | 16:0 | 18:3(9Z,12Z,15Z) | 15 % |

The glycolipids were assembled using the CHARMM-GUI´s glycolipid builder tool. Naming convention as defined by CHARMM36 (Huang et al., 2017). PG – phosphatidyl glycerol, YPPG – palmitoleoyl palmitoyl; YLiPG – palmitoleoyl linolenoyl, PLE – palmitoyl linolenoyl, DI – dilinolenoyl, DGDG – digalactosyl diacyl glycerol, MGDG – monogalactosyl diacyl glycerol, SQDG – sulfoquinovosyl diacyl glycerol. Unsaturated fatty acid bonds are noted in brackets.

## Notes

### Competing Interest Statement

The authors have declared no competing interest.

## References

Abraham, M. J., Murtola, T., Schulz, R., Páll, S., Smith, J. C., Hess, B., and Lindahl, E. (2015) GROMACS: High performance molecular simulations through multi-level parallelism from laptops to supercomputers. SoftwareX 1-2, 19–25 (doi.org/10.1016/j.softx.2015.06.001)

Alami, M., Lüke, I., Deitermann, S., Eisner, G., Koch, H. G., Brunner, J., and Müller, M. (2003) Differential interactions between a twin-arginine signal peptide and its translocase in Escherichia coli. Mol. Cell 12, 937–946 (doi.org/10.1016/S1097-2765(03)00398-8)

Alder, N.N., and Theg, S.M. (2003) Energy use by biological protein transport pathways. Trends Biochem. Sci. 28, 442–451 (doi: 10.1016/S0968-0004(03)00167-1)

Aldridge, C., Spence, E., Kirkilionis, M. A., Frigerio, L., and Robinson, C. (2008) Tat-dependent targeting of Rieske iron-sulphur proteins to both the plasma and thylakoid membranes in the cyanobacterium Synechocystis PCC6803. Mol. Microbiol. 70, 140–150 (doi.org/10.1111/j.1365-2958.2008.06401.x)

Asher, A. H., and Theg, S. M. (2021) Electrochromic shift supports the membrane destabilization model of Tat-mediated transport and shows ion leakage during Sec transport. Proc. Natl. Acad. Sci. U.S.A. 118, e2018122118 (doi.org/10.1073/pnas.2018122118)

Berghöfer, J., and Klösgen, R. B. (1999) Two distinct translocation intermediates can be distinguished during protein transport by the TAT (delta pH) pathway across the thylakoid membrane. FEBS Lett. 460, 328–332 (doi.org/10.1016/S0014-5793(99)01365-4)

Berks, B. C., Sargent, F., de Leeuw, E., Hinsley, A. P., Stanley, N. R., Jack, R. L., Buchanan, G., and Palmer, T. (2000) A novel protein transport system involved in the biogenesis of bacterial electron transfer chains. Biochim. Biophys. Acta Bioenerg. 1459, 325–330 (doi.org/10.1016/S0005-2728(00)00168-7)

Best, R. B., Zhu, X., Shim, J., Lopes, P. E. M., Mittal, J., Feig, M., and MacKerell, A. D., Jr. (2012) Optimization of the additive CHARMM all-atom protein force field targeting improved sampling of the backbone phi, psi and side-chain chi1 and chi2 dihedral angles. J. Chem. Theory Comput. 8, 3257–3273 (doi.org/10.1021/ct300400x)

Braun, H.-P., and Schmitz, U.K. (1999) The protein-import apparatus of plant mitochondria. Planta 209, 267–274 (doi.org/10.1007/s004250050632)

Bolhuis, A., Mathers, J. E., Thomas, J. D., Barrett, C. M. L., and Robinson, C. (2001) TatB and TatC form a functional and structural unit of the twin-arginine translocase from Escherichia coli. J. Biol. Chem. 276, 20213–20219 (doi.org/10.1074/jbc.M100682200)

Brüser, T., and Sanders, C. (2003) An alternative model of the twin arginine translocation system. Microbiol. Res. 158, 7–17 (doi.org/10.1078/0944-5013-00176)

Brüser, T., and Sanders, C. (2026) The mechanism of Tat-dependent protein translocation. Microbial Cell 13, 169–185 (doi.org/10.15698/mic2026.05.875)

Carrie, C., Weißenberger, S., and Soll, J. (2016) Plant mitochondria contain the protein translocase subunits TatB and TatC. J. Cell Sci. 129, 3935–3947 (doi.org/10.1242/jcs.190975)

Cline, K., and Mori, H. (2001) Thylakoid delta pH-dependent precursor proteins bind to a cpTatC-Hcf106 complex before Tha4-dependent transport. J. Cell Biol. 154, 719–730 (doi.org/10.1083/jcb.200105149)

Dabney-Smith, C., Mori, H., and Cline, K. (2003) Requirement of a Tha4-conserved transmembrane glutamate in thylakoid Tat translocase assembly revealed by biochemical complementation. J. Biol. Chem. 278, 43027–43033 (doi.org/10.1074/jbc.M307923200)

Deme, J. C., Bryant, O. J., Batista, M. R. B., Stansfeld, P. J., Berks, B. C., and Lea, S. M. (2026) Structure and substrate recognition by the bacterial twin-arginine translocation (Tat) core complex. Nat. Microbiol. 11, 2047–2064 (doi.org/10.1038/s41564-026-02399-z)

Dittmar, J., Schlesier, R., and Klösgen, R. B. (2014) Tat transport of a Sec passenger leads to both completely translocated as well as membrane-arrested passenger proteins. Biochim. Biophys. Acta Mol. Cell Res. 1843, 446–453 (doi.org/10.1016/j.bbamcr.2013.11.025)

Fan, E., Jakob, M., and Klösgen, R. B. (2010) One signal is enough: Stepwise transport of two distinct passenger proteins by the Tat pathway across the thylakoid membrane. Biochem. Biophys. Res. Commun. 398, 438–443 (doi.org/10.1016/j.bbrc.2010.06.095)

Fincher, V., Dabney-Smith, C., and Cline, K. (2003) Functional assembly of thylakoid delta pH-dependent/Tat protein transport pathway components in vitro: In vitro assembly of thylakoid Tat pathway components. Eur. J. Biochem. 270, 4930–4941 (doi.org/10.1046/j.1432-1033.2003.03894.x)

Frielingsdorf, S., Jakob, M., and Klösgen, R. B. (2008) A stromal pool of TatA promotes Tat-dependent protein transport across the thylakoid membrane. J. Biol. Chem. 283, 33838–33845 (doi.org/10.1074/jbc.M806334200)

Gohlke, U., Pullan, L., McDevitt, C. A., Porcelli, I., de Leeuw, E., Palmer, T., Saibil, H. R., and Berks, B. C. (2005) The TatA component of the twin-arginine protein transport system forms channel complexes of variable diameter. Proc. Natl. Acad. Sci. U.S.A. 102, 10482–10486 (doi.org/10.1073/pnas.0503558102)

Goosens, V. J., De-San-Eustaquio-Campillo, A., Carballido-López, R., and van Dijl, J. M. (2015) A Tat Ménage à Trois — the role of Bacillus subtilis TatAc in Twin-arginine protein translocation. Biochim. Biophys. Acta Mol. Cell Res. 1853, 2745–2753. (doi.org/10.1016/j.bbamcr.2015.07.022)

Gowers, R. J., Linke, M., Barnoud, J., Reddy, T. J. E., Melo, M. N., Seyler, S. L., Dotson, D. L., Domanski, J., Buchoux, S., Kenney, I. M., and Beckstein, O. (2016) MDAnalysis: A Python package for the rapid analysis of molecular dynamics simulations. In: Benthall, S., and Rostrup, S. (eds.), Proceedings of the 15th Python in Science Conference, 98–105 (doi.org/10.25080/Majora-629e541a-00e)

Habersetzer, J., Moore, K., Cherry, J., Buchanan, G., Stansfeld, P. J., and Palmer, T. (2017) Substrate-triggered position switching of TatA and TatB during Tat transport in Escherichia coli. Open Biol. 7, 170091 (doi.org/10.1098/rsob.170091)

Hauer, R. S., Schlesier, R., Heilmann, K., Dittmar, J., Jakob, M., and Klösgen, R. B. (2013) Enough is enough: TatA demand during Tat-dependent protein transport. Biochim. Biophys. Acta Mol. Cell Res. 1833, 957–965 (doi.org/10.1016/j.bbamcr.2013.01.030)

Hauer, R. S., Freudl, R., Dittmar, J., Jakob, M., and Klösgen, R. B. (2017) How to achieve Tat transport with alien TatA. Sci. Rep. 7, 8808 (doi.org/10.1038/s41598-017-08818-w)

Hou, B., Heidrich, E. S., Mehner-Breitfeld, D., and Brüser, T. (2018) The TatA component of the twin-arginine translocation system locally weakens the cytoplasmic membrane of Escherichia coli upon protein substrate binding. J. Biol. Chem. 293, 7592–7605 (doi.org/10.1074/jbc.RA118.002205)

Hu, Y., Zhao, E., Li, H., Xia, B., and Jin, C. (2010) Solution NMR structure of the TatA component of the twin-arginine protein transport system from gram-positive bacterium Bacillus subtilis. J. Am. Chem. Soc. 132, 15942–15944 (doi.org/10.1021/ja1053785)

Huang, J., Rauscher, S., Nawrocki, G., Ran, T., Feig, M., de Groot, B. L., Grubmüller, H., and MacKerell, A. D., Jr. (2017) CHARMM36m: An improved force field for folded and intrinsically disordered proteins. Nat. Methods 14, 71–73 (doi.org/10.1038/nmeth.4067)

Hulford, A., Hazell, L., Mould, R. M., and Robinson, C. (1994) Two distinct mechanisms for the translocation of proteins across the thylakoid membrane, one requiring the presence of a stromal protein factor and nucleotide triphosphates. J. Biol. Chem. 269, 3251–3256 (doi.org/10.1016/S0021-9258(17)41855-2)

Humphrey, W., Dalke, A., and Schulten, K. (1996) VMD: Visual molecular dynamics. J. Mol. Graph. 14, 33–38 (doi.org/10.1016/0263-7855(96)00018-5)

Jakob, M., Kaiser, S., Gutensohn, M., Hanner, P., and Klösgen, R. B. (2009) Tat subunit stoichiometry in Arabidopsis thaliana challenges the proposed function of TatA as the translocation pore. Biochim. Biophys. Acta Mol. Cell Res. 1793, 388–394 (doi.org/10.1016/j.bbamcr.2008.09.006)

Jessup, S., Arachchi, R. S. M., and Carrie, C. (2026) Arabidopsis thaliana loss-of-function chloroplast tatA mutants display an albino phenotype indicating a chloroplast-only function. Biochim. Biophys. Acta Mol. Cell Res. 1873, 120068 (doi.org/10.1016/j.bbamcr.2025.120068)

Jo, S., Kim, T., and Im, W. (2007) Automated builder and database of protein/membrane complexes for molecular dynamics simulations. PLoS ONE 2, e880 (doi.org/10.1371/journal.pone.0000880)

Jo, S., Kim, T., Iyer, V. G., and Im, W. (2008) CHARMM-GUI: A web-based graphical user interface for CHARMM. J. Comput. Chem. 29, 1859–1865 (doi.org/10.1002/jcc.20945)

Jo, S., Lim, J. B., Klauda, J. B., and Im, W. (2009) CHARMM-GUI membrane builder for mixed bilayers and its application to yeast membranes. Biophys. J. 97, 50–58 (doi.org/10.1016/j.bpj.2009.04.013)

Jorgensen, W. L., Chandrasekhar, J., Madura, J. D., Impey, R. W., and Klein, M. L. (1983) Comparison of simple potential functions for simulating liquid water. J. Chem. Phys. 79, 926–935 (doi.org/10.1063/1.445869)

Klauda, J. B., Venable, R. M., Freites, J. A., O’Connor, J. W., Tobias, D. J., Mondragon-Ramirez, C., Vorobyov, I., MacKerell, A. D., Jr., and Pastor, R. W. (2010) Update of the CHARMM all-atom additive force field for lipids: Validation on six lipid types. J. Phys. Chem. B 114, 7830–7843 (doi.org/10.1021/jp101759q)

Lee, J., Cheng, X., Swails, J. M., Yeom, M. S., Eastman, P. K., Lemkul, J. A., Wei, S., Buckner, J., Jeong, J. C., Qi, Y., Jo, S., Pande, V. S., Case, D. A., Brooks, C. L., III, MacKerell, A. D., Jr., Klauda, J. B., and Im, W. (2016) CHARMM-GUI input generator for NAMD, GROMACS, AMBER, OpenMM, and CHARMM/OpenMM simulations using the CHARMM36 additive force field. J. Chem. Theory Comput. 12, 405–413 (doi.org/10.1021/acs.jctc.5b00935)

Lee, J., Patel, D. S., Ståhle, J., Park, S.-J., Kern, N. R., Kim, S., Lee, J., Cheng, X., Valvano, M. A., Holst, O., Knirel, Y. A., Qi, Y., Jo, S., Klauda, J. B., Widmalm, G., and Im, W. (2019) CHARMM-GUI membrane builder for complex biological membrane simulations with glycolipids and lipoglycans. J. Chem. Theory Comput. 15, 775–786 (doi.org/10.1021/acs.jctc.8b01066)

Liu, P., Agrafiotis, D. K., and Theobald, D. L. (2010) Fast determination of the optimal rotational matrix for macromolecular superpositions. J. Comput. Chem. 31, 1561–1563 (doi.org/10.1002/jcc.21439)

Meng, E. C., Goddard, T. D., Pettersen, E. F., Couch, G. S., Pearson, Z. J., and Ferrin, T. E. (2006) Tools for integrated sequence-structure analysis with UCSF Chimera. BMC Bioinformatics 7, 339 (doi.org/10.1186/1471-2105-7-339)

Meng, E. C., Goddard, T. D., Pettersen, E. F., Couch, G. S., Pearson, Z. J., Morris, J. H., and Ferrin, T. E. (2023) UCSF ChimeraX: Tools for structure building and analysis. Protein Sci. 32, e4792 (doi.org/10.1002/pro.4792)

Michaud-Agrawal, N., Denning, E. J., Woolf, T. B., and Beckstein, O. (2011) MDAnalysis: A toolkit for the analysis of molecular dynamics simulations. J. Comput. Chem. 32, 2319–2327 (doi.org/10.1002/jcc.21787)

Mori, H., Summer, E. J., Ma, X., and Cline, K. (1999) Component specificity for the thylakoidal Sec and Delta pH-dependent protein transport pathways. J. Cell Biol. 146, 45–56. (doi.org/10.1083/jcb.146.1.45)

Mori, H., Summer, E. J., and Cline, K. (2001) Chloroplast TatC plays a direct role in thylakoid (Delta)pH-dependent protein transport. FEBS Lett. 501, 65–68 (doi.org/10.1016/s0014-5793(01)02626-6)

Mori, H., and Cline, K. (2002) A twin arginine signal peptide and the pH gradient trigger reversible assembly of the thylakoid delta pH/Tat translocase. J. Cell Biol. 157, 205–210 (doi.org/10.1083/jcb.200202048)

Mould, R. M., and Robinson, C. (1991) A proton gradient is required for the transport of two lumenal oxygen-evolving proteins across the thylakoid membrane. J. Biol. Chem. 266, 12189–12193 (doi.org/10.1016/S0021-9258(18)98879-4)

Natale, P., Brüser, T., and Driessen, A. J. M. (2008) Sec- and Tat-mediated protein secretion across the bacterial cytoplasmic membrane: Distinct translocases and mechanisms. Biochim. Biophys. Acta Biomembr. 1778, 1735–1756 (doi.org/10.1016/j.bbamem.2007.07.015)

Nurizzo, D., Halbig, D., Sprenger, G.A., Baker, E.N. (2001) Crystal structures of the precursor form of glucose-fructose oxidoreductase from *Zymomonas mobilis* and its complexes with bound ligands Biochem. 40, 13857–13867 (doi: 10.1021/bi011355d)

Palmer, T., and Berks, B. C. (2012) The Twin-arginine translocation (Tat) protein export pathway. Nature Rev. Microbiol. 10, 483–96 (doi.org/10.1038/nrmicro2814)

Pettersson, P., Ye, W., Jakob, M., Tannert, F., Klösgen, R. B., and Mäler, L. (2018) Structure and dynamics of plant TatA in micelles and lipid bilayers studied by solution NMR. FEBS J. 285, 1886–1906 (doi.org/10.1111/febs.14452)

Petrů, M., Wideman, J., Moore, K., Alcock, F., Palmer, T., and Doležal, P. (2018) Evolution of mitochondrial TAT translocases illustrates the loss of bacterial protein transport machines in mitochondria. BMC Biol. 16, 141 (doi.org/10.1186/s12915-018-0607-3)

Pogozheva, I. D., Armstrong, G. A., Kong, L., Hartnagel, T. J., Carpino, C. A., Gee, S. E., Picarello, D. M., Rubin, A. S., Lee, J., Park, S., Lomize, A. L., and Im, W. (2022) Comparative molecular dynamics simulation studies of realistic eukaryotic, prokaryotic, and archaeal membranes. J. Chem. Inf. Model. 62, 1036–1051 (doi.org/10.1021/acs.jcim.1c01514)

Ramasamy, S., Abrol, R., Suloway, C. J. M., and Clemons, W. M. (2013) The glove-like structure of the conserved membrane protein TatC provides insight into signal sequence recognition in twin-arginine translocation. Structure 21, 777–788 (doi.org/10.1016/j.str.2013.03.004)

Reimers, M., Jakob, M., and Klösgen, R. B. (2025) The thylakoidal Tat receptor complex appears as a homo-trimeric TatC core with three associated TatB subunits. Biochim. Biophys. Acta Mol. Cell Res. 1872, 120024 (doi.org/10.1016/j.bbamcr.2025.120024)

Rodrigue, A., Chanal, A., Beck, K., Müller, M., and Wu, L.-F. (1999) Co-translocation of a periplasmic enzyme complex by a hitchhiker mechanism through the bacterial Tat pathway. J. Biol. Chem. 274, 13223–13228 (doi.org/10.1074/jbc.274.19.13223)

Rodriguez, F., Rouse, S. L., Tait, C. E., Harmer, J., De Riso, A., Timmel, C. R., Sansom, M. S. P., Berks, B. C., and Schnell, J. R. (2013) Structural model for the protein-translocating element of the twin-arginine transport system. Proc. Natl. Acad. Sci. U.S.A. 110, E1092–E1101 (doi.org/10.1073/pnas.1219486110)

Rollauer, S. E., Tarry, M. J., Graham, J. E., Jääskeläinen, M., Jäger, F., Johnson, S., Krehenbrink, M., Liu, S.-M., Lukey, M. J., Marcoux, J., McDowell, M. A., Rodriguez, F., Roversi, P., Stansfeld, P. J., Robinson, C. V., Sansom, M. S. P., Palmer, T., Högbom, M., Berks, B. C., and Lea, S. M. (2012) Structure of the TatC core of the twin-arginine protein transport system. Nature 492, 210–214 (doi.org/10.1038/nature11683)

Rose, R. W., Brüser, T., Kissinger, J. C., and Pohlschröder, M. (2002) Adaptation of protein secretion to extremely high-salt conditions by extensive use of the twin-arginine translocation pathway. Mol. Microbiol. 45, 943–950 (doi.org/10.1046/j.1365-2958.2002.03090.x)

Sargent, F., Bogsch, E. G., Stanley, N. R., Wexler, M., Robinson, C., Berks, B. C., and Palmer, T. (1998) Overlapping functions of components of a bacterial Sec-independent protein export pathway. EMBO J. 17, 3640–3650 (doi.org/10.1093/emboj/17.13.3640)

Schäfer, K., Künzler, P., Klingl, A., Eubel, H., and Carrie, C. (2020) The plant mitochondrial TAT pathway is essential for complex III biogenesis. Curr. Biol. 30, 1832–1842.e5 (doi.org/10.1016/j.cub.2020.01.001)

Theobald, D. L. (2005) Rapid calculation of RMSD using a quaternion-based characteristic polynomial. Acta Crystallogr. A 61, 478–480 (doi.org/10.1107/S0108767305015266)

Tran, V., Bricker, T.M., and Theg, S.M. (2026) Molecular dynamic studies on the interaction of a TatA oligomer with Tat translocon substrates. Biochim. Biophys. Acta Biomembr. 1868, 184510–184523 (doi: 10.1016/j.bbamem.2026.184510)

van der Spoel, D., Lindahl, E., Hess, B., Groenhof, G., Mark, A. E., and Berendsen, H. J. C. (2005) GROMACS: Fast, flexible, and free. J. Comput. Chem. 26, 1701–1718 (doi.org/10.1002/jcc.20291)

van Eerden, F. J., de Jong, D. H., de Vries, A. H., Wassenaar, T. A., and Marrink, S. J. (2015) Characterization of thylakoid lipid membranes from cyanobacteria and higher plants by molecular dynamics simulations. Biochim. Biophys. Acta Biomembr. 1848, 1319–1330 (doi.org/10.1016/j.bbamem.2015.02.025)

Wagener, N., Ackermann, M., Funes, S., and Neupert, W. (2011) A pathway of protein translocation in mitochondria mediated by the AAA-ATPase Bcs1. Mol. Cell 44, 191–202 (doi.org/10.1016/j.molcel.2011.07.036)

Wieczór, M., Czub, J., and Orozco, M. (2025) Gromologist: A GROMACS-oriented utility library for structure and topology manipulation. SoftwareX 30, 102118 (doi.org/10.1016/j.softx.2025.102118)

Wolf, M. G., Hoefling, M., Aponte-Santamaría, C., Grubmüller, H., and Groenhof, G. (2010) g_membed: Efficient insertion of a membrane protein into an equilibrated lipid bilayer with minimal perturbation. J. Comput. Chem. 31, 2169–2174 (doi.org/10.1002/jcc.21507)

Wu, E. L., Cheng, X., Jo, S., Rui, H., Song, K. C., Dávila-Contreras, E. M., Qi, Y., Lee, J., Monje-Galvan, V., Venable, R. M., Klauda, J. B., and Im, W. (2014) CHARMM-GUI membrane builder toward realistic biological membrane simulations. J. Comput. Chem. 35, 1997–2004 (doi.org/10.1002/jcc.23702)

Yesylevskyy, S. O. (2007) ProtSqueeze: Simple and effective automated tool for setting up membrane protein simulations. J. Chem. Inf. Model. 47, 1986–1994 (doi.org/10.1021/ci600553y)

Zhang, Y., Wang, L., Hu, Y., and Jin, C. (2014) Solution structure of the TatB component of the twin-arginine translocation system. Biochim. Biophys. Acta Biomembr. 1838, 1881–1888 (doi.org/10.1016/j.bbamem.2014.03.015)

Zhao, Z., and Sazanov, L. A. (2026) Structure of E. coli twin-arginine translocase (Tat) complex with bound cargo. Mol. Cell 86, 2572–2585.e4 (doi.org/10.1016/j.molcel.2026.05.026)

Zoufaly, S., Fröbel, J., Rose, P., Flecken, T., Maurer, C., Moser, M., and Müller, M. (2012) Mapping Precursor-binding Site on TatC Subunit of Twin Arginine-specific Protein Translocase by Site-specific Photo Cross-linking. J. Biol. Chem. 287, 13430–13441 (doi.org/10.1074/jbc.m112.343798)

