## Supplementary material for "Thylakoidal Tat translocase - a role model for Tat-dependent protein transport": Fig.S1

### suppl. Figure S1

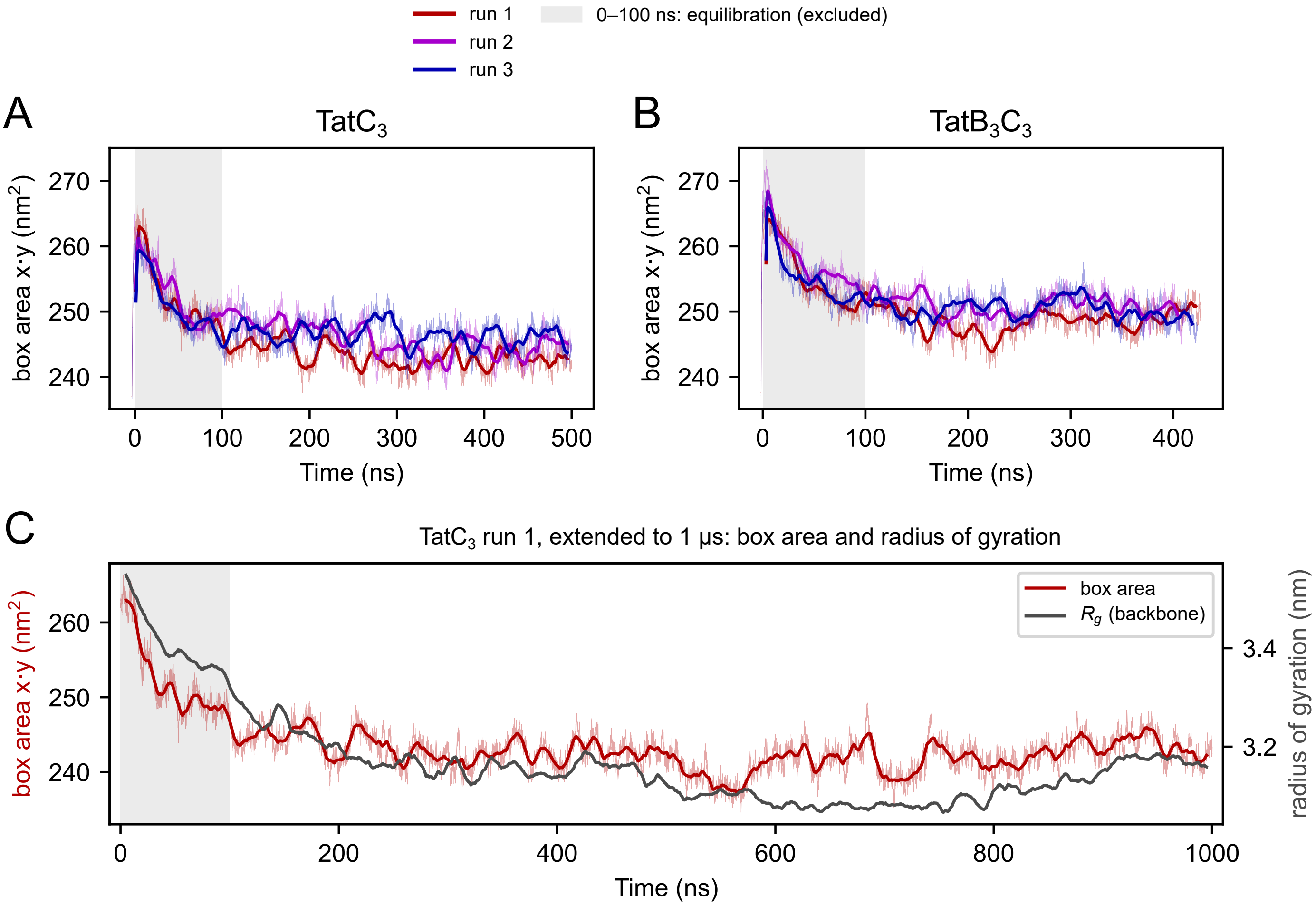


**suppl. Figure S1:Membrane relaxation and long-term stability of thylakoidal $TatC_3$ and $TatB_3C_3$ complexes from pea.**

As a consequence of the inflation of the protein in the membrane when using the membed method, the membrane expanded (measured by box area/XY dimensions) at the start of the production phase but re-equilibrated within ~100 ns. Shown for **(A)** $TatC_3$ simulations and **(B)** $TatB_3C_3$ simulations. **(C)** Run 1 of the $TatC_3$ simulations was extended to 1 ∝s and plotted alongside the box area to show general stability of the membrane dimensions and protein RMSD.
