## Supplementary material for "Thylakoidal Tat translocase - a role model for Tat-dependent protein transport": Fig.S2

### suppl. Figure S2

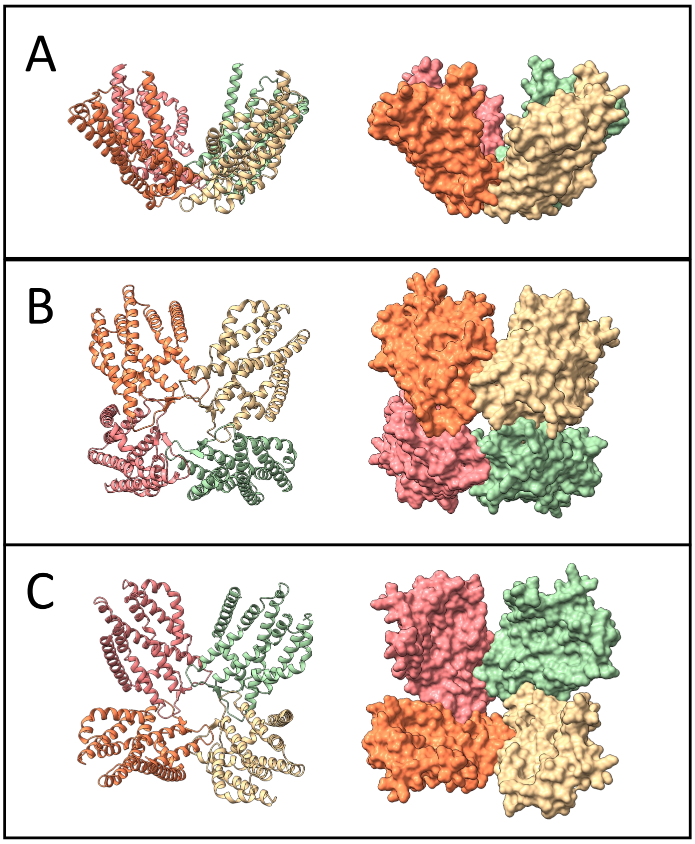



**suppl. Figure S2: AF3 prediction of a putative tetrameric $TatC_4$ structure of pea.**
**(A–C)** Cartoon (*left*) and surface representations (*right*) of a potential $TatC_4$ complex from *Pisum sativum* shown in *side* **(A)**, *bottom* **(B)**, and *top view* **(C)**. The four individual TatC subunits are displayed in *different colors* to distinguish their relative positions within the assembly.
