## Supplementary material for "Thylakoidal Tat translocase - a role model for Tat-dependent protein transport": Fig.S3

### suppl. Figure S3

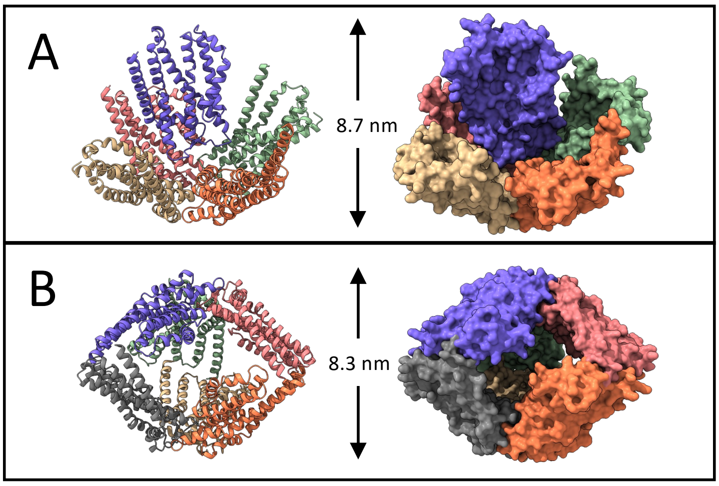


**suppl. Figure S3: AF3 prediction (*side view*) of putative pentameric (A) and hexameric (B) TatC structures of *Pisum sativum*.**
Neither of the predicted structures would fit in size nor with respect to the orientation of their membrane anchors into a lipid bilayer of ~ 5 nm.
