## Supplementary material for "Thylakoidal Tat translocase - a role model for Tat-dependent protein transport": Fig.S4

### suppl. Figure S4

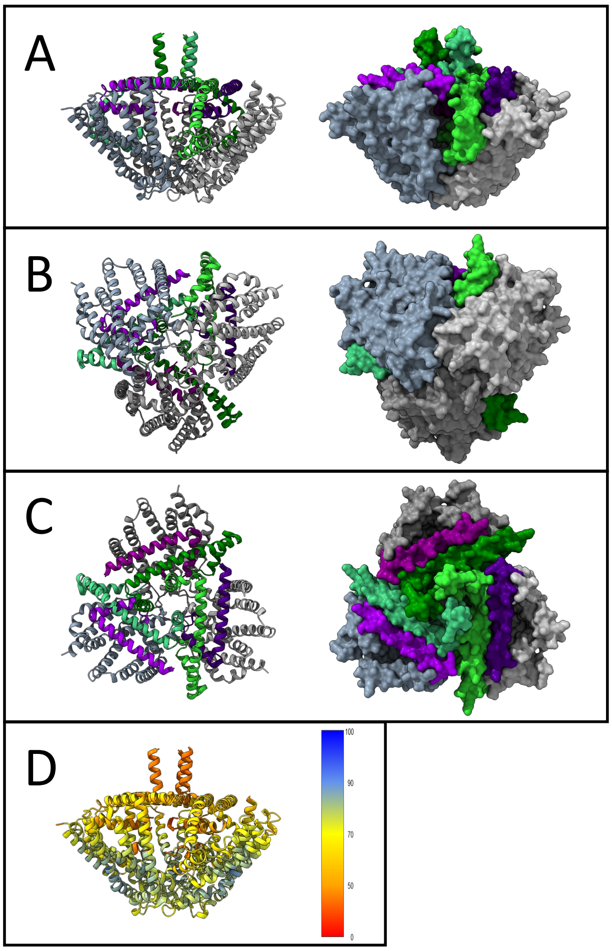



**suppl. Figure S4: AF3 prediction of a potential $TatA_3B_3C_3$ complex of pea thylakoids.**
**(A–C)** Cartoon (*left*) and surface representations (*right*) of a potential thylakoidal $TatA_3B_3C_3$ complex shown in *side* **(A)**, *bottom* **(B)**, and *top view* **(C)**. The three TatA subunits are displayed in *different shades of violet* to visualize their position next to the TatB subunits (given in *green*) within the cavities of the TatC trimer. **(D)** Cartoon of the $TatA_3B_3C_3$ complex shown in **(A),** given as a pLDDT-colored representation indicating the local confidence values of the prediction. For further details, see the legends to Figures 1 and 4.
