## Supplementary material for "Thylakoidal Tat translocase - a role model for Tat-dependent protein transport": Fig.S5

### suppl. Figure S5

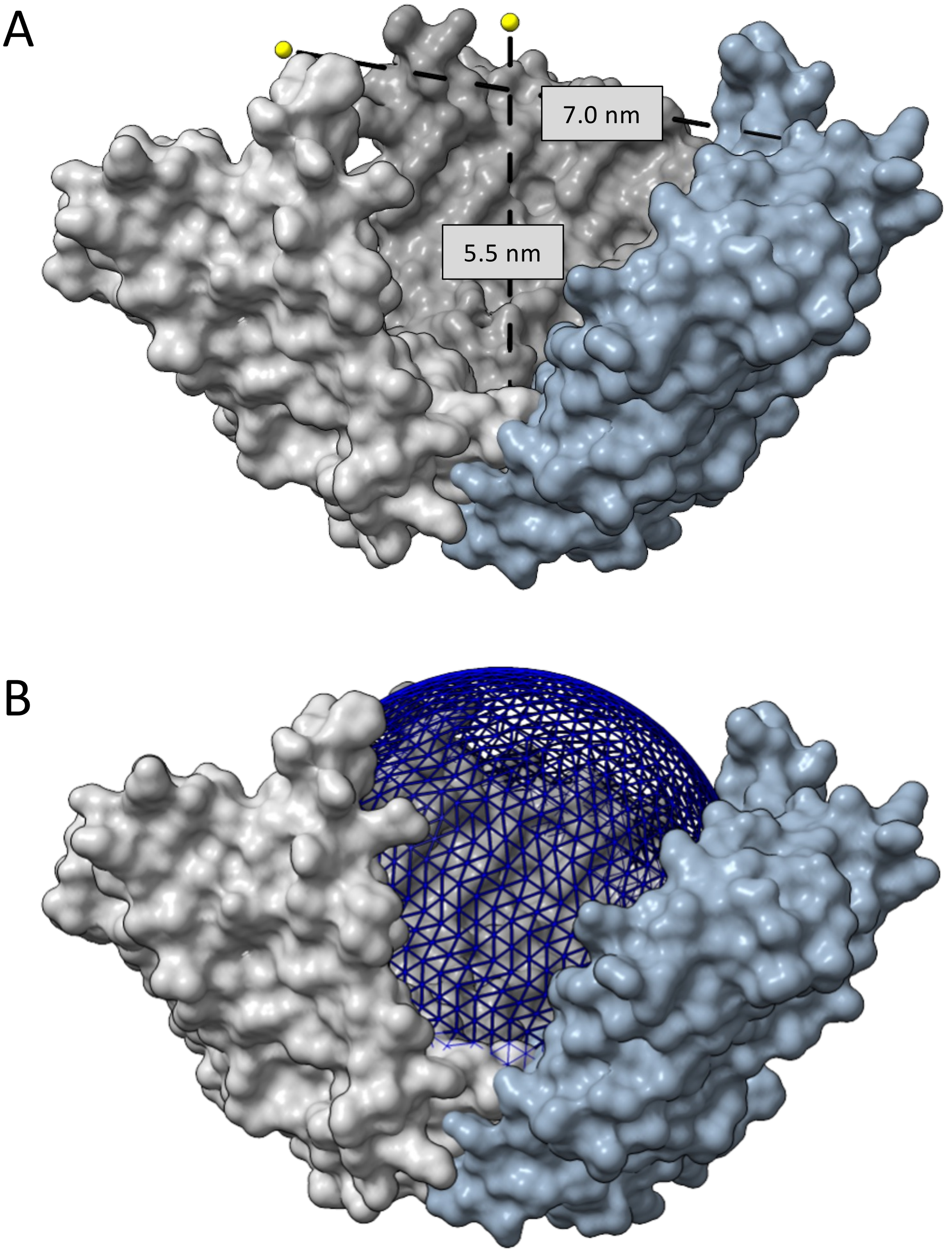


**suppl. Figure S5: Calculation of the inner volume of the bowl-like cavity of pea thylakoidal $TatC_3$ complexes.**

Surface representations of a predicted $TatC_3$ complex from *Pisum sativum* shown in side view. **(A)** The volume of the bowl-like opening was calculated from the inner distances of the cavity (~ 7.0 nm and ~ 5.5 nm, respectively). For further details, see Materials and Methods. **(B)** A virtual sphere with a volume of ~ 100 $nm^3$ (diameter ~ 5.8 nm, shown in *blue*) is placed within the bowl-like cavity.
