## Supplemental Material for "Thylakoidal Tat translocase - a role model for Tat-dependent protein transport"

### Supplementary Material

#### Insertion of a membrane protein into a pre-equilibrated lipid bilayer using gmx mdrun -membed

This protocol describes the insertion of a membrane protein (complex) into an already equilibrated, protein-free lipid bilayer using the `-membed` option of `gmx mdrun`. The method follows the approach of ProtSqueeze (Yesylevskyy, 2007) as implemented in g_membed (Wolf et al., 2009) and was adapted from the tutorial by Aponte-Santamaría (see References) and discussions on the GROMACS forum. A step-by-step description is also available at the GROMACS forum (https://gromacs.bioexcel.eu/t/using-membed-option-in-gromacs/12279/4).

In contrast to approaches that assemble a membrane around a protein, `-membed` operates on an existing membrane patch. Whether this is advantageous depends on the requirements of the respective system. All simulations were set up for the all-atom CHARMM36m force field.

In brief, the protein is first shrunk in the *xy*-plane (here to 0.1 of its original size; shrinking in *z* is possible but generally not recommended), and all molecules overlapping with the shrunken protein are removed. Subsequently, a short MD simulation is performed in which the protein is gradually expanded to its original size, displacing the remaining overlapping molecules.

#### 1. Software

- **GROMACS 2019.6**, the last release in which `-membed` is functional, installed via conda:

```
conda create -n gromacs_2019 -c conda-forge
gromacs=2019.6=nompi_h5f56185_100
```

- **Gromologist** (Wieczór, https://gitlab.com/KomBioMol/gromologist), a Python package for manipulating GROMACS structure and topology files. Its use is optional but simplifies the merging steps:

```
pip install gromologist
```

- Later steps (ion addition, minimization, equilibration, production) can be carried out with a current GROMACS version.

#### 2. Input files

*Membrane without protein, after equilibration (CHARMM-GUI, GROMACS format):*

- `step6.6_equilibration.gro`
- `topol.top`
- `index.ndx`
- the complete `toppar/` directory
- `step6.0_minimization.mdp` (any valid .mdp file is sufficient, as it is only required for `gmx genion`, see Step 8)

*Protein:*

- `protein.pdb`
- Optionally, protein topology files (`.top`/`.itp`, e.g. `PROA.itp`) from a CHARMM-GUI setup containing the identical protein and force field. In the present case, the CHARMM-GUI topology could not be used directly and a protein topology was generated from the .pdb file

(Step 1). The CHARMM-GUI file `PROA.itp` was nevertheless used as the source of the position restraints (Step 2). For generating the topology, the CHARMM36m force field for GROMACS (directory `charmm36.ff/`, obtained from the MacKerell laboratory, https://mackerell.umaryland.edu/charmm_ff.shtml#gromacs) must be present in the working directory. This is not required if a suitable protein topology is already available.

*Files specific to membed (modified from the tutorial by Aponte-Santamaría):*

- `membed.mdp`
- `membed.dat` (annotated with explanations of the parameters)

Many entries in `membed.mdp` may be dispensable but were retained unchanged. All files are placed in a new working directory.

#### 3. Notes on file formats

The following points are essential for the merging steps below.

- A `.gro` file lists the coordinates of all atoms of the system at a given time point.
- `.top` and `.itp` files are topology files. They (i) define the properties of atom, bond, angle, etc. types in the `[ ...types ]` sections, which originate from the force field; (ii) define for each `[ moleculetype ]` which atoms, bonds, angles, etc. are used and in which order (`[ atoms ]`, `[ bonds ]`, …), referring to the types defined before; and (iii) define the number of each molecule in the `[ molecules ]` section of `[ system ]`, in a fixed order, referring to the defined molecule types.
- The main topology (`.top`) usually imports further topology files via `#include "xyz.itp"` statements, which may in turn include other files. The entire include hierarchy is read when a topology is loaded.
- A `.gro` file contains no information about molecular membership or connectivity; this information is taken from the topology. Entries in the `.gro` file and the topology are matched in the order given by the topology. The order of molecules in the coordinate file must therefore match the order in `[ molecules ]` (if a protein is listed last in `[ molecules ]`, its atoms must be last in the `.gro` file).

#### 4. Procedure

##### *Step 1: Generation of protein coordinates and topology*

```
gmx pdb2gmx -f <yourprotein>.pdb -o prot.gro -p prot.top
```

- Select the force field (here: CHARMM36 from the working directory) and the water model (here: CHARMM36-modified TIP3P) when prompted.
- The command generates a coordinate file (`prot.gro`), a main topology (`prot.top`), and several `*.itp` include files.

Conversion to `.gro` format is probably not required, since a `.pdb` file should also be accepted (not tested here). `pdb2gmx` can also write `.pdb` output if only the topology is needed.

##### *Step 2: Handling of macro-based position restraints*

CHARMM-GUI uses macros (e.g. `POSRES_FC_BB`) in its `.itp` files to set the force constants of position restraints for backbone and side chains individually for each equilibration step (the actual values are assigned in the `.mdp` files). To retain this feature:

- Copy the position restraint block of the `PROA.itp` file (from a CHARMM-GUI setup with the identical protein sequence and force field) into a new file `prot_posres.itp`:

```
#ifdef POSRES
[ position_restraints ]
...
#endif
```

- Alternatively, restraints generated by `pdb2gmx` may be used.
- When using the CHARMM-GUI restraints, delete the `posre...itp` files generated by `pdb2gmx`, as well as the following block at the end of each `prot_Protein_chain_*.itp` file generated by `pdb2gmx`:

```
; Include Position restraint file
#ifdef POSRES
#include "posre_Protein_chain_A.itp"
#endif
```

The file `prot_posres.itp` is included into the merged topology in Step 10.

##### *Step 3: Orientation and centering of the protein*

The principal axes of the protein were aligned with the global coordinate axes and the protein was placed at the center of mass (COM) of the membrane.

- Determine the COM of the membrane (select group `MEMB` when prompted):

```
gmx traj -f step6.6_equilibration.gro -s step6.6_equilibration.gro -ox -com -n
```

The COM coordinates are found in the last line of the output file `coord.xvg` (the first value, the time, is ignored), e.g.:

```
0 6.38741 6.53658 5.56973
```

- Center the protein at these coordinates and align its principal axes (select group `System`):

```
gmx editconf -f prot.gro -o prot_c.gro -center 6.38741 6.53658 5.56973 -princ
```

When the COM coordinates are copied from `coord.xvg`, the separators between values (possibly tabs) must be replaced by whitespace.

##### *Step 4: Merging of protein and membrane structures*

The structure files can be merged manually, which is error-prone; here, Gromologist was used (Python):

```
import gromologist as gml

# load the membrane structure first
p = gml.Pdb("step6.6_equilibration.gro")

# add the oriented and centered protein
p.insert_from("prot_c.gro")
p.save_gro("combined.gro")
```

##### *Step 5: Cleaning and merging of the topologies*

*Cleaning of the protein topology* (Python):

```
ptop = gml.Top("prot.top")

# remove unused entries
ptop.clear_sections()
```

```
# may take a while
ptop.clear_ff_params()

# make the file self-contained, i.e. explicitly add the
# information from all include statements
ptop.explicit_defines()
ptop.add_ff_params()
ptop.save_top("prot_clean.top")
```

*Merging of the topologies* (Python). The order must be identical to that in the `.gro` file, i.e. the membrane topology is loaded first and the protein is added subsequently:

```
# ignore_missing_defines allows macro-based position restraints
t = gml.Top("topol.top", ignore_missing_defines=True)

t.add_parameters_from_file("prot_clean.top")
t.add_molecule_from_file("prot_clean.top")

# optionally, to check for missing force field parameters:
# t.find_missing_ff_params()

# add all protein copies; here a homotrimer of chain A
t.add_molecules_to_system(molname="Protein_chain_A", nmol=3)

# overwrites the original topol.top
t.save_top("topol.top")
```

It is advisable to keep a backup copy of the original `topol.top`.

##### *Step 6: Preparation of index groups for membed*

`-membed` requires index groups corresponding to the entries in `membed.mdp`. A new index file is created:

```
gmx make_ndx -f combined.gro
```

The following groups are created by copying and renaming existing groups (group numbers are examples and depend on the system):

- Protein, renamed to `SOLU`:

```
11
name 22 SOLU
```

- Solvent (here TIP3) and solvated ions, combined with the pipe operator and renamed to `SOLV`:

```
10|8|9
name 23 SOLV
```

- All lipids and lipid constituents, renamed to `MEMB`:

```
2|3|4|5|6|7
name 24 MEMB
```

The input is terminated with `q`.

##### *Step 7: Execution of gmx mdrun -membed*

Prior to the run, the protein is shrunk and all overlapping molecules are removed; subsequently, the protein is gradually expanded during a short MD run (see above). The commands are executed with GROMACS 2019:

```
conda activate gromacs_2019
```

```
# two warnings are expected, hence -maxwarn 2
gmx grompp -f membed.mdp -p topol.top -c combined.gro -n index.ndx \
    -o membed.tpr -maxwarn 2

gmx mdrun -membed membed.dat -s membed.tpr -mn index.ndx -v \
    -c membed_out.gro -x membed_out.xtc -e membed_out.edr -g
membed_out.log
```

When prompted, the group `SOLU` is selected, followed by `MEMB`.

Notes:

- `-membed` runs on a single core without parallelization or GPU support. The default of 1000 steps required more than 10 min on a workstation CPU (~5 GHz).
- **The console output reports the number of molecules of each type removed in the first step. These numbers must be recorded.** membed writes an updated `.gro` file but does not update the topology. The `[ molecules ]` section at the end of the original `topol.top` (backup first) must therefore be corrected manually by subtracting, for each molecule type, the number of removed molecules, e.g.:

```
[ molecules ]
; Compound  #mols
GLPD        252   ; 13 removed
GLPB        180   ; 7 removed
GLPC         36   ; 1 removed
...
Protein_chain_A  3
```

- The result should be inspected visually (e.g. `membed_out.gro` and `membed_out.xtc` in VMD) to detect artifacts.
- The initial protein size (`membed.dat`) and the size of the supplied membrane may require optimization. The larger the initial protein size, the more lipids are removed, with a consequent loss of membrane area. With an initial factor of 0.1, the total area of the simulation box may actually increase slightly.
- If the protein complex is larger in one leaflet than in the other (here: upper leaflet), the parameter `ndiff` in `membed.dat` can be used to remove additional lipids from that leaflet (here `ndiff = 30` in the production setup; the provided `membed.dat` uses `ndiff = 0`).

Subsequent steps should be performed with a current GROMACS version, e.g. in a new shell session.

##### *Step 8: Neutralization of the net charge*

Insertion of the protein typically introduces a net charge, which is neutralized by adding ions. First, an updated index file is generated (no new groups are required; terminate with `q`):

```
gmx make_ndx -f membed_out.gro
```

A run input file is generated. Any valid `.mdp` file can be used, since no simulation is performed (here: a CHARMM-GUI minimization file):

```
gmx grompp -f step6.0_minimization.mdp -p topol.top -c membed_out.gro \
    -r membed_out.gro -o membed_temp.tpr -maxwarn 1
```

Ions are then added. `CLA` and `SOD` are to be replaced by the names of the negative and positive ions, which must be defined in the topology. The solvent group (here TIP3) is selected when prompted:

```
gmx genion -s membed_temp.tpr -neutral -nname CLA -pname SOD \
    -p topol.top -o step5_input.gro -n index.ndx
```

`gmx genion` updates the topology automatically. The output name `step5_input.gro` was chosen for compatibility with the default CHARMM-GUI simulation run script.

##### *Step 9: Final index file*

Because ions were added, the index file is regenerated:

```
gmx make_ndx -f step5_input.gro
```

For use of the CHARMM-GUI `.mdp` files (minimization, equilibration, production), the groups `SOLU`, `SOLV`, and `MEMB` are created as in Step 6 (numbers are examples), and in addition a group combining `SOLU` and `MEMB`:

```
11
name 22 SOLU
10|8|9
name 23 SOLV
2|3|4|5|6|7
name 24 MEMB
22|24
```

The input is terminated with `q`.

##### *Step 10: Inclusion of macro-based position restraints*

To retain the macro-based position restraints, `prot_posres.itp` (Step 2) is included in the merged `topol.top`. For this, the end of each protein `[ moleculetype ]` section (e.g. `Protein_chain_A`, `_B`, …), i.e. the position before the next `[ moleculetype ]` or `[ system ]` directive, is located, and the following line is added as the **last line of each protein**:

```
#include "prot_posres.itp"
```

Example:

```
...
[ moleculetype ]
; Name            nrexcl
Protein_chain_A     3
...
[ cmap ]
...
 4080  4082  4084  4090  4092  1
 4090  4092  4094  4097  4099  1

#include "prot_posres.itp"

[ system ]
; Name
Title

[ molecules ]
; Compound  #mols
GLPD        246   ; 252 before membed
...
```

In the present case, the `[ cmap ]` section was the last entry of each protein `[ moleculetype ]`, and the `#include` statement was added after each `[ cmap ]` section. This step cannot be performed before the Gromologist-based merging (Steps 4–5), since Gromologist attempts to read `prot_posres.itp` but cannot yet handle the macros.

The system is then ready for energy minimization, equilibration, and production runs (e.g. using the CHARMM-GUI `.mdp` files and run script).

#### References


Yesylevskyy, S. O. (2007). ProtSqueeze: simple and effective automated tool for setting up membrane protein simulations. *J. Chem. Inf. Model.* 47, 626–634. https://doi.org/10.1021/ci600553y

Wolf, M. G., Hoefling, M., Aponte-Santamaría, C., Grubmüller, H., Groenhof, G. (2010). g_membed: Efficient insertion of a membrane protein into an equilibrated lipid bilayer with minimal perturbation. *J. Comput. Chem.* 31, 2169–2174. https://doi.org/10.1002/jcc.21507

Aponte-Santamaría, C. Tutorial: biological membranes. https://mptg-cbp.github.io/teaching/tutorials/membranes/index.html

GROMACS forum: Problem with energy exclusion groups using gmx mdrun -membed. https://gromacs.bioexcel.eu/t/problem-with-energy-exclusion-groups-using-gmx-mdrun-membed/1993

Wieczór, M. Gromologist. https://gitlab.com/KomBioMol/gromologist
